# A genome-scale siRNA perturbation atlas mapped by HiMAP-seq

**DOI:** 10.64898/2026.12.07.771289

**Authors:** Yumei Wang, Xianwen Zhang, Yunfan Luo, Wei Shao, Yan Luo, Shengrong Li, Pan Qin, Mingming Wei, Mingyuan Qin, Chao Hu, Jiaxiang Yang, Zhen Ye, Lei Xiang, Yingying Li, Juan Li, Yu Tian, Richard Y. Xu, Dengke Ma, Lijun Huang, Dale Guo, Zhi Xie, Yun Deng, Junquan Xu, Yu Zhou, Dong Wang

**Affiliations:** School of Basic Medical Sciences, Chinese Medicine Germplasm Resources Innovation and Effective Uses Key Laboratory of Sichuan Province, Chengdu University of Traditional Chinese Medicine, Chengdu, China; TaiKang Center for Life and Medical Sciences, Hubei Provincial Research Center for Basic Biological Sciences, College of Life Sciences, Wuhan University, Wuhan, China; Beijing Key Laboratory of Tumor Resistance Mechanism and Clinical Translation, Chinese Institutes for Medical Research, Capital Medical University, Beijing, China; Iomics Biosciences, Inc., Beijing, China; Dazhou Integrated Traditional Chinese and Western Medicine Hospital, Dazhou, China; Department of Biology, University of California, San Diego, La Jolla, CA, USA; School of Pharmacy, Chengdu University of Traditional Chinese Medicine, Chengdu, China; Guangzhou National Laboratory, Guangzhou, China; Yibin Vocational College of Medicine and Health, Yibin, China

## Abstract

Although combining single-cell transcriptome sequencing with pooled CRISPR interference has transformed functional mapping, it remains constrained by dropouts and fitness bias. Here, we overcome these limitations using arrayed siRNA knockdown and targeted bulk transcriptome profiling to generate the HiMAP-seq Genetic Perturbation Atlas (HiGPA), encompassing 29,449 transcriptomes from 9,286 gene knockdowns, yielding robust signatures for an unprecedented and confident set of 8,119 perturbed genes. Using this arrayed, bulk and dense dataset, we reconstruct global human gene regulatory networks, identify ZNF816 as a direct transcriptional activator of *CD274* (PD-L1), and assign pathway-level annotations to uncharacterized genes. Furthermore, integrative analysis of genetic and chemical perturbations identifies the G protein subunit Gαz as a new druggable target. Crucially, HiGPA provides a solid benchmark for Artificial Intelligence Virtual Cell models, improving their predictive accuracy and cross-context generalizability. Collectively, HiGPA offers an information-rich resource for decoding human gene regulation and accelerating therapeutic discovery.

## INTRODUCTION

Systematic genetic perturbation coupled with transcriptomic profiling provides a foundational framework for linking genotype to molecular phenotype^1–3^. The architecture of human cellular states is governed by intricate gene regulatory networks (GRNs)^4^. Historically, deciphering these networks relied on low-dimensional readouts, such as cell viability, proliferation rates, or the expression of a handful of surface markers. However, these restrictive endpoints fail to capture the pleiotropic and compensatory nature of regulatory biology. Conversely, global transcriptomic profiling captures information-rich molecular states, enabling researchers to systematically trace how diverse perturbations rewire complex regulatory networks^1,2^.

Over the past decade, pooled CRISPR screening paired with single-cell RNA sequencing (scRNA-seq), exemplified by Perturb-seq and CROP-seq, has substantially advanced this paradigm^5,6^. These platforms allow thousands of genetic perturbations to be interrogated simultaneously within a single vessel while preserving single-cell transcriptional information. Pioneering genome-scale CRISPR interference (CRISPRi) Perturb-seq studies demonstrated that massively parallel perturbation maps can dissect complex cellular phenotypes, classify gene functions, and reconstruct gene regulatory networks at global scale^1^. More recently, large-scale pooled Perturb-seq atlases have been extended to human induced pluripotent stem cells (hiPSCs)^7^ and primary human CD4+ T cells across stimulation states^8^, further highlighting the value of high-content genetic screening for dissecting context-dependent gene regulation and single-cell heterogeneity.

Nevertheless, mapping genetic perturbations at genome scale continues to involve substantial practical and technical trade-offs among cellular resolution, molecular sampling depth, and perturbation coverage^9^. In conventional poly-A-based droplet scRNA-seq screens, total sequencing bandwidth is distributed across millions of individual cells, resulting in sparse gene-expression matrices subject to pervasive technical dropout and stochastic zero-inflation^10,11^. Compounding this issue, standard poly-A capture protocols reverse-transcribe substantial intronic, intergenic, and non-coding sequences, such that typically only about half of sequencing reads map confidently to exonic coding regions^12,13^. Although recent probe-based single-cell Perturb-seq platforms improve transcript capture sensitivity^8^, achieving reliable differential expression estimates in pooled formats still requires profiling tens of millions of single cells and aggregating them into pseudobulks. Together, pervasive sparsity and reduced per-perturbation coding-read depth limit statistical power for detecting subtle regulatory effects at genome scale^9^.

Beyond sequencing and sampling depth constraints, pooled CRISPR screens face biological biases related to cellular fitness. Stable expression of dCas9 effectors and lentivirally integrated guide RNAs requires prolonged culture and selection windows, typically spanning 6 to 14 days^1,7,8^. During this period, perturbations targeting core essential genes undergo strong negative selection, causing cells harboring growth-arresting or lethal perturbations to deplete from the population pool prior to transcriptomic capture^14^. Consequently, even genome-scale pooled CRISPRi screens across cancer cell lines, hiPSCs, and primary T cells suffer from fitness-induced depletion of essential genes and typically recover approximately 1,600 to 2,000 strong perturbation signatures per cellular context out of >10,000 targeted genes^1,7,8^.

Establishing dense, scalable platforms that combine rapid post-transcriptional silencing with uniform, high-depth molecular quantification remains an important goal for functional genomics. We recently developed HiMAP-seq (Highly Multiplexed and Parallel sequencing), a scalable platform that integrates direct in-well cell processing, early sample indexing, and targeted probe hybridization to deliver high-depth transcriptomic readouts^15^. Rather than requiring microfluidic single-cell encapsulation, the assay measures in-well bulk expression for each perturbed condition in a deterministically arrayed format. By deploying targeted hybridization probes, this technology directs sequencing toward protein-coding transcripts rather than non-coding or intronic sequences. More importantly, by using transient synthetic siRNAs to engage the endogenous cytoplasmic Argonaute/RISC complex^16,17^, it achieves rapid post-transcriptional mRNA clearance within 72 hours, capturing primary transcriptional responses before extensive cell death or compensatory rewiring eliminates essential gene signatures.

Here, we apply this arrayed screening strategy to construct the HiMAP-seq Genetic Perturbation Atlas (HiGPA). We evaluate how arrayed and bulk transcriptomic profiling overcomes single-cell sparsity, fitness bias and sequencing inefficiency, thereby enabling the recovery of high-confidence signatures for 8,119 perturbed genes in the breast cancer cell line MDA-MB-231. We then use this high-density resource to reconstruct global human gene regulatory networks, discovering and validating the zinc finger protein ZNF816 as a direct transcriptional activator of the immune checkpoint *CD274* (PD-L1). By mapping the perturbation landscape, we assign pathway-level functional annotations to hundreds of previously uncharacterized genes and identify a previously unrecognized functional coupling between the spliceosome-associated factors RED and SYF1. Furthermore, by integrating this genetic perturbation atlas with chemical perturbation transcriptomics, we identify new druggable targets, nominating Gαz as a direct binding target of quassinoid natural products. Finally, we show that the quantitative rigor, low zero-inflation, and uniform depth of HiGPA provide a solid benchmark for training and evaluating Artificial Intelligence Virtual Cell (AIVC) models, significantly improving their predictive accuracy and cross-context generalizability.

## RESULTS

### A genome-scale and bulk transcriptomic atlas of 9,286 arrayed siRNA perturbations enabled by HiMAP-seq

To establish a comprehensive, high-throughput functional genomics platform that mitigates the bottlenecks of pooled CRISPRi with scRNA-seq, we integrated arrayed siRNA knockdown with HiMAP-seq. Specifically, we expanded the molecular coverage of HiMAP-seq to span the human transcriptome, targeting 18,747 protein-coding genes, and coupled this multiplexed readout with arrayed siRNA-mediated gene silencing to generate a genome-scale perturbation atlas in MDA-MB-231 cells (Figure 1A). We first validated siRNA knockdown efficiency at both the protein and transcript levels in the reverse transfection way. In MDA-MB-231 cells stably expressing EGFP, transfection with an *EGFP*-targeting siRNA (siEGFP) markedly diminished EGFP fluorescence compared with a non-targeting control siRNA (siNC) (Figures 1B and 1C). Concordantly, targeting endogenous transcripts yielded robust mRNA clearance: siRNAs directed against the canonical housekeeping gene *GAPDH* and a representative library target, *THRA*, reduced target transcript abundance by >80%, confirming the high efficiency of our lipofection-based siRNA knockdown workflow (Figures 1D and 1E).

**Figure 1.**
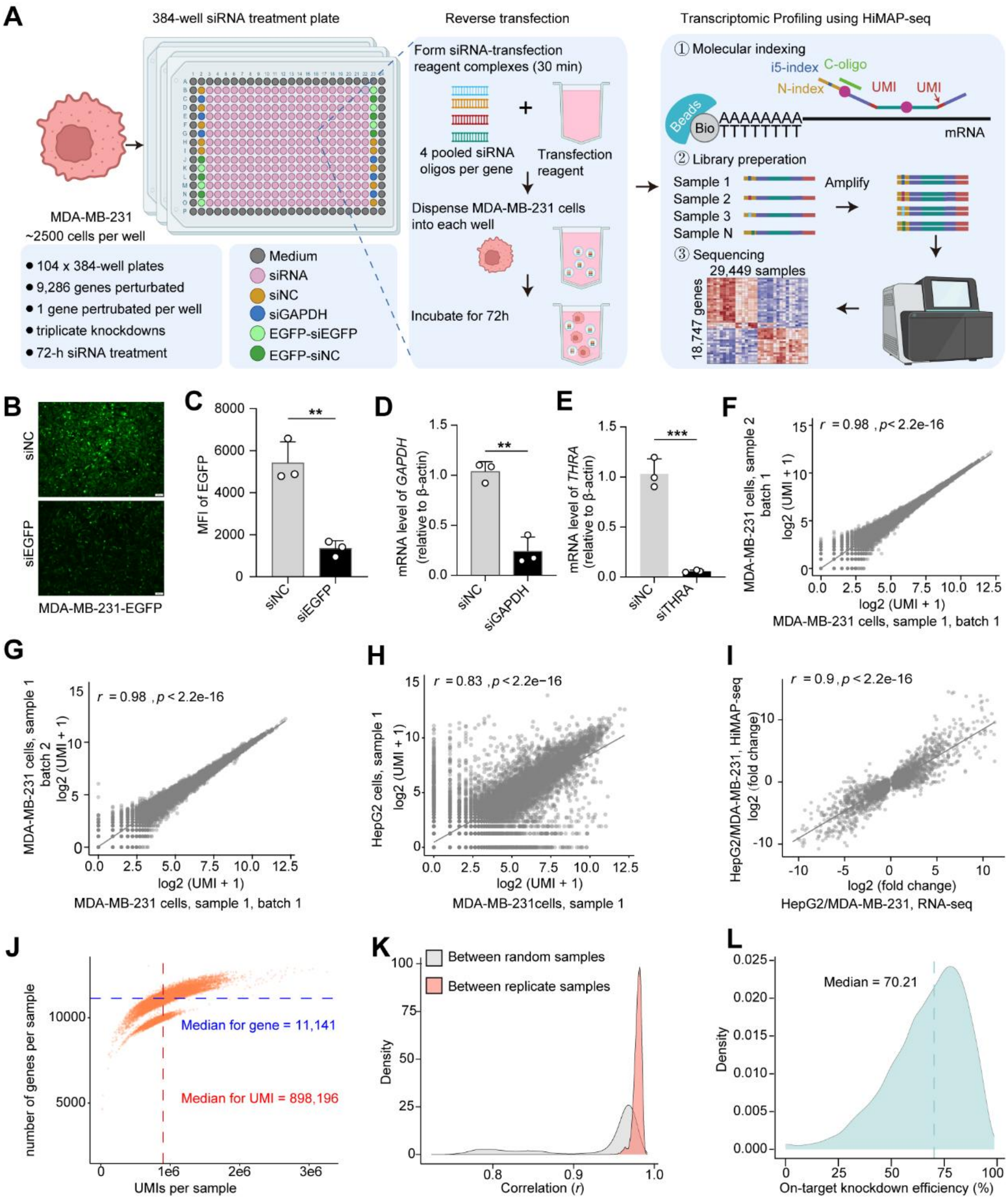
Generation and evaluation of genome-scale transcriptomic atlas of 9,286 arrayed siRNA perturbations enabled by HiMAP-seq. **A**, Schematic of the experimental workflow for genome-wide siRNA-mediated gene silencing and transcriptomic profiling using HiMAP-seq. **B**, Representative fluorescence images of EGFP-expressing MDA-MB-231 cells treated with negative-control siRNA (siNC) or *EGFP*-targeting siRNA (siEGFP). Images were acquired using a 10× objective. Scale bar, 200 μm. **C**, Quantification of EGFP fluorescence intensity in the cells shown in (**B**). **D–E**, RT-qPCR analysis of knockdown efficiency for *GAPDH* (**D**) and *THRA* (**E**) following treatment with the corresponding siRNAs. **F–G**, Pearson correlations analysis of gene expression profiles between biological replicates within the same experimental batch (intra-batch: **F**) or from different experimental batch (inter-batch: **G**) in MDA-MB-231 cells. **H**, Pearson correlation analysis of gene expression profiles between samples subjected to HepG2 cells or MDA-MB-231 cells, respectively. **I**, Pearson correlation analysis of gene expression changes measured by HiMAP-seq and matched bulk RNA-seq between HepG2 cells and MDA-MB-231 cells. **J**, Scatterplot of UMIs per sample versus number of genes with non-zero counts per sample in HiGPA. **K**, Distribution of pairwise Pearson correlation coefficients between gene-expression profiles from biological replicates subjected to the same perturbation and those of 9,372 randomly selected sample pairs subjected to different perturbations. **L**, Distribution of on-target knockdown efficiencies across gene-silencing perturbations. Data in (**C–E**) are presented as mean ± SD for three biological replicates (n=3). Statistical significance in (**C–E** and **F–I**) was assessed using two-sided Student’s t test. \*\**p* < 0.01, and \*\*\**p* < 0.001.

We next evaluated the quantitative fidelity and reproducibility of the transcriptome-wide HiMAP-seq assay. Transcriptomic profiles demonstrated high concordance across biological replicates and experimental batches in MDA-MB-231 cells, yielding Pearson correlation coefficients of 0.98 for both comparisons (Figures 1F and 1G). Comparable reproducibility was independently confirmed in HepG2 cells, with Pearson correlations of 0.98 and 0.97 for intra- and inter-batch assessments, respectively (Figures S1A and S1B). Cross-lineage comparison between MDA-MB-231 and HepG2 profiles yielded a lower Pearson correlation of 0.83 (Figure 1H), reflecting consistent measurement of shared baseline transcripts alongside expected lineage-specific regulatory differences. Furthermore, benchmarking HiMAP-seq against matched conventional bulk RNA-seq showed strong concordance across gene expression levels (Pearson *r* = 0.90; Figure 1I), confirming the quantitative accuracy of the transcriptome-wide platform.

To construct the genetic perturbation atlas, we knocked down 9,286 expressed genes in MDA-MB-231 cells. Each gene was targeted in an arrayed format in biological triplicate using a pool of four distinct siRNAs, and the resulting transcriptional responses were profiled using the transcriptome-wide HiMAP-seq panel. The resulting resource, HiGPA, comprises 29,449 transcriptomic profiles, including 27,749 gene knockdown profiles and 1,700 control profiles (1,040 siNC, 624 siGAPDH,18 EGFP-siNC, and 18 EGFP-siEGFP), with expression measurements for 18,747 genes (Figure 1A). Collectively, this effort yielded 552,080,403 gene-expression measurements across the perturbation atlas. Individual profiles exhibited a median of 898,196 unique molecular identifiers (UMIs) and 11,141 detected genes (UMI >0), providing dense molecular sampling throughout the dataset (Figure 1J). Biological replicate profiles for the same perturbation exhibited markedly higher transcriptional concordance than pairs of distinct perturbations (Figure 1K), demonstrating that the observed signatures reflect reproducible, perturbation-specific transcriptional programs.

We then evaluated perturbation efficacy across the arrayed siRNA library by directly quantifying target transcript knockdown. Across the perturbation compendium, the median on-target knockdown efficiency reached 70.21%, demonstrating potent target suppression across most profiled genes (Figure 1L). Together, these quality-control and benchmarking metrics establish the genome-scale coverage, high knockdown efficiency, and quantitative reproducibility of HiGPA.

### Arrayed and bulk transcriptomic profiling bypasses single-cell sparsity, fitness bias, and sequencing inefficiency

Having established HiGPA, we systematically benchmarked its data characteristics against published pooled single-cell perturbation datasets, focusing on expression sparsity, fitness bias and sequencing read utilization. We first assessed the completeness of transcriptomic measurements by quantifying the fraction of zero-valued expression entries at both the sample and gene levels. HiGPA exhibited a median sample-level zero-inflation of 18.71%, substantially lower than those observed a across three published single-cell perturbation datasets (54.09% to 75.72%; Figure 2A). The difference was even more pronounced at the gene level, with a median zero fraction of only 0.44% in HiGPA, compared with 55.90%-81.22% in single-cell datasets (Figure 2B).

**Figure 2.**
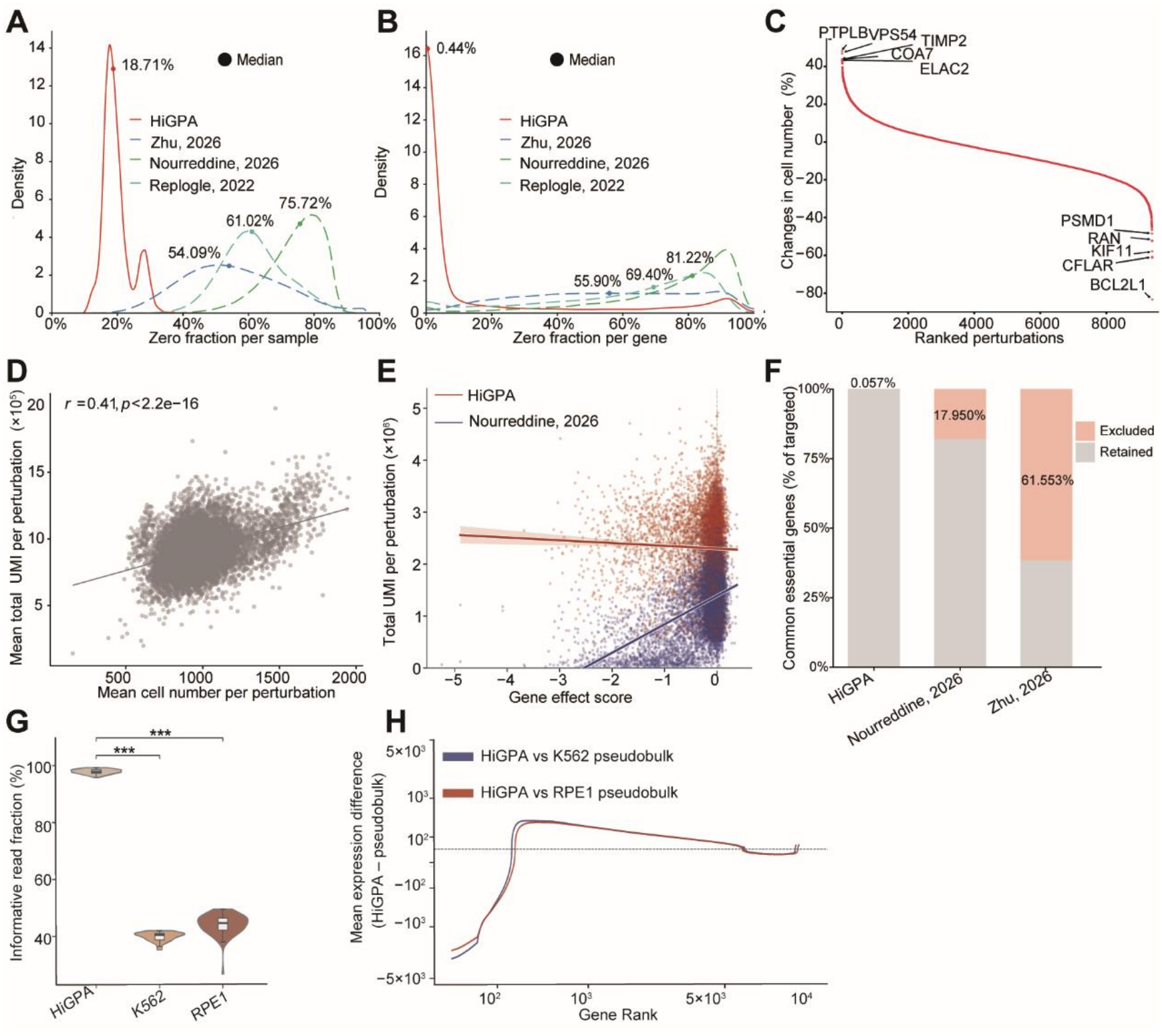
Arrayed transcriptomic profiling mitigates expression sparsity and fitness-associated perturbation loss while improving sequencing read utilization. **A–B**, Distributions of the fraction of zero-valued expression measurements per sample (**A**) and per gene (**B**) across HiGPA and published single-cell CRISPRi perturbation datasets. Dots indicate the median of each distribution. **C**, Waterfall plot showing the relative changes in cell number at 72 h following individual gene knockdowns in MDA-MB-231 cells. Cell counts were normalized to the mean cell count of siNC controls on the corresponding replicate plate and averaged across three biological replicates. Genes were ranked according to their mean relative changes in cell number. **D**, Pearson correlation between cell numbers and total UMI counts at 72 h after siRNA transfection, each averaged across three biological replicates. Each point represents one gene perturbation in HiGPA. **E**, Distribution of total UMI counts per gene perturbation in HiGPA and the published single-cell CRISPRi perturbation dataset from Nourreddine et al. (2026). Genes were ranked according to their mean DepMap CRISPR gene-effect scores. Lines indicate linear regression fits. **F**, Proportions of targeted common essential genes excluded or retained following quality-control filtering in HiGPA and published single-cell CRISPRi perturbation datasets. Proportions were calculated relative to the total number of common essential genes targeted in each dataset. **G**, Comparison of informative read fractions, defined as the proportions of sequencing reads contributing to gene expression quantification, across HiGPA and published single-cell CRISPRi perturbation datasets. **H**, Differences in mean expression between HiGPA and K562 or RPE1 pseudobulk profiles, with genes independently ranked by mean expression within each dataset. Statistical significance in (**D**) was assessed using two-sided Student’s t test. Statistical significance in (**G**) was assessed using two-sided Mann–Whitney U test. \*\*\**p* < 0.001.

Another major challenge in genome-scale pooled perturbation profiling is fitness-associated sampling bias, whereby perturbations that compromise cell survival or proliferation become underrepresented^14^. Our data showed that live-cell imaging at 72 h after siRNA transfection revealed substantial variation in cell abundance across individual gene perturbations, with the knockdowns producing the great reductions in cell number predominantly targeting common essential genes, like *BCL2L1*, *CFLAR*, and *KIF11* (Figure 2C, Table S1). Mean cell numbers were moderately correlated with mean total UMI counts across HiGPA perturbations (Pearson’s *r* = 0.41, *p* < 2.2 × 10⁻¹⁶; Figure 2D), suggesting a potential contribution of cellular fitness to molecular sampling depth. To assess the extent of fitness-associated bias, we ranked targeted genes according to their mean DepMap CRISPR gene-effect scores. Linear regression revealed a pronounced reduction in UMI counts with increasing gene essentiality in the single-cell perturbation dataset from Nourreddine et al., whereas HiGPA exhibited minimal dependence on gene essentiality (Figure 2E). Consistent with this observation, only one of the 1,767 targeted common essential genes was excluded during quality-control filtering in HiGPA (*BCL2L1*; 0.057%), compared with 17.950% and 61.553% in the datasets from Nourreddine et al. and Zhu et al., respectively (Figure 2F). Notably, *BCL2L1* knockdown also produced the greatest reduction in cell number in HiGPA.

We further examined the efficiency with which sequencing reads contributed to gene expression quantification. In contrast to conventional poly(A)-based transcript capture, HiMAP-seq employs gene-specific hybridization probes to selectively capture targeted transcripts. Consequently, approximately 92% of sequencing reads in HiGPA were successfully assigned to targeted protein-coding genes, significantly exceeding the corresponding fractions in the published genome-scale K562 and RPE1 Perturb-seq datasets^1^ (Figure 2G). Moreover, relative to the K562 and RPE1 pseudobulk profiles, HiGPA exhibited a more balanced distribution of transcript abundance, with reduced representation of genes at extreme high expression spectrum and greater representation of moderately expressed genes (Figure 2H).

Beyond mitigating technical sparsity, the 72-hour transient post-transcriptional silencing window of HiGPA allowed uniform, high-depth capture of transcriptional responses for core essential genes, spliceosome components, and cell-cycle regulators. In pooled CRISPRi formats, cells bearing these lethal perturbations are outcompeted over the 1- to 2-week selection period, reducing their representation prior to sequencing^7,8,14^. By physically isolating each perturbation in an arrayed format, HiGPA preserves the acute transcriptomic consequences of growth-arresting target clearance. Together, HiGPA provides a dense, quantitatively continuous feature matrix that overcomes biological fitness depletion, technical dropout and sequencing inefficiency from single-cell perturbation atlas.

### Global regulatory network reconstruction identifies new regulations

To leverage the perturbation atlas for systematic inference of gene regulatory networks, we focused on 8,119 high-confidence gene perturbations that elicited robust transcriptional responses, defined as knockdown efficiency ≥30% and ≥ 100 differentially expressed genes (DEGs). Notably, the 8,119 high-confidence gene perturbations represent roughly a fourfold increase over the 1,600–2,000 strong perturbations reported in each of these three single-cell datasets, reflecting the high data quality of HiGPA (Figure S2). By integrating perturbation-induced differential expression signatures with observational gene co-expression patterns from primary breast invasive carcinoma (BRCA) cohorts in The Cancer Genome Atlas (TCGA), as detailed in Methods, we reconstructed a genome-scale regulatory network (Figures 3A and S3A). The resulting network encompasses 13,076 genes interconnected by 644,049 putative regulatory edges. Notably, 7,659 of these edges overlapped with curated regulations documented in the Drug Repurposing Knowledge Graph (DRKG, https://github.com/gnn4dr/DRKG)^18^, whereas the remaining 636,390 represent previously unannotated associations, providing an extensive compendium of candidate regulatory interactions (Figure 3B).

**Figure 3.**
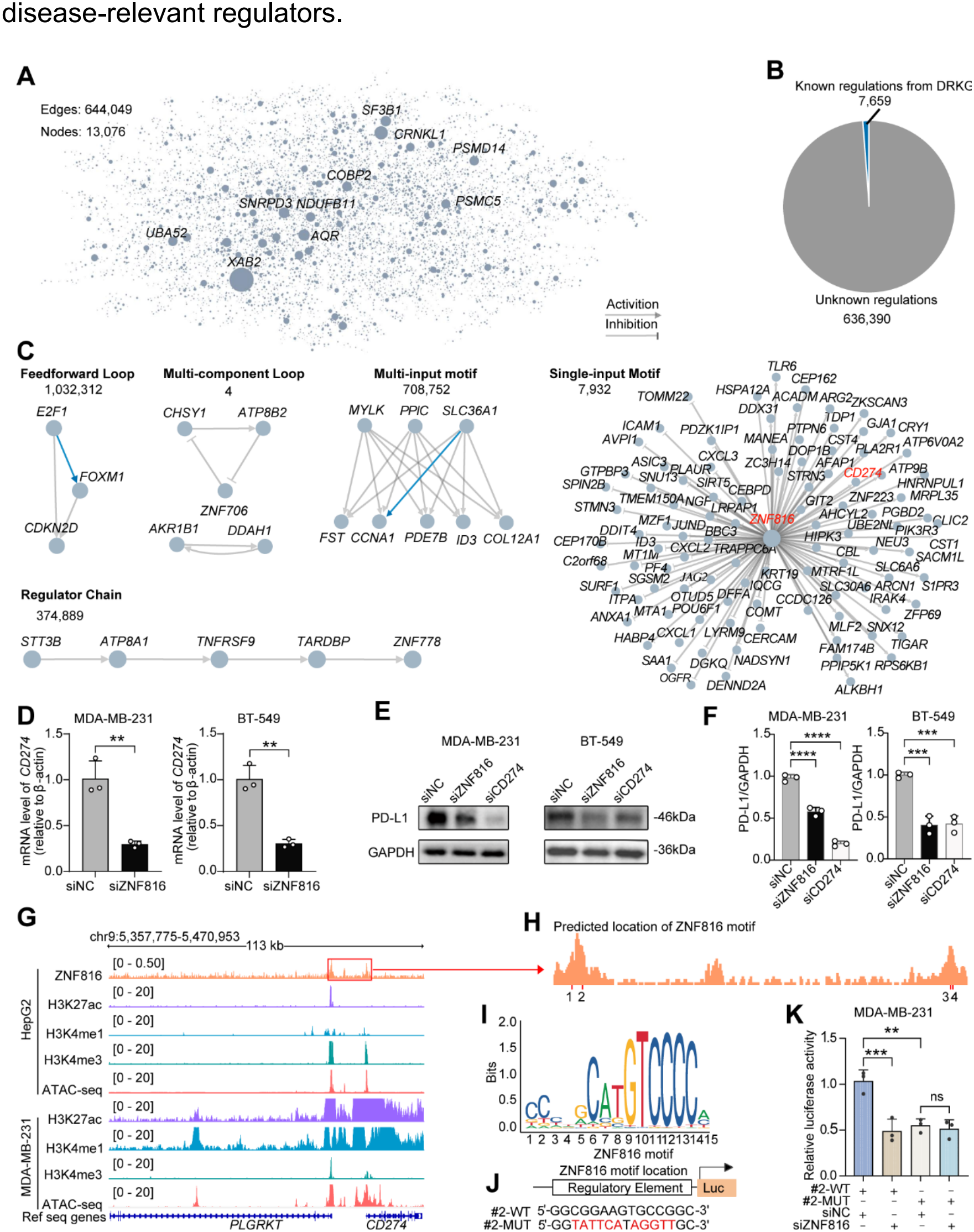
Regulatory network reconstruction identifies ZNF816 as a transcriptional activator of PD-L1. **A**, Genome-wide regulation network reconstructed from perturbation-induced transcriptional responses and visualized using Cytoscape. **B**, Proportions of regulations in the reconstructed network that overlap with known regulation curated in the DRKG database. **C**, Five representative regulatory network motifs and their frequencies in the reconstructed network. Blue edges indicate regulations documented in DRKG, whereas gray edges indicate previously unknown regulations identified by the perturbation-based network analysis. **D**, RT-qPCR analysis of *CD274* mRNA expression following *ZNF816* knockdown in MDA-MB-231 and BT-549 cells. **E–F**, Western blot analysis (**E**) and corresponding densitometric quantification (**F**) of PD-L1 protein expression following *ZNF816* knockdown in MDA-MB-231 and BT-549 cells. **G**, Genome browser tracks showing ZNF816 occupancy, histone modifications (H3K27ac, H3K4me1, H3K4me3), and chromatin accessibility (ATAC-seq) at the *PLGRKT* and *CD274* loci in HepG2 cells, together with the corresponding histone modification and ATAC-seq profiles in MDA-MB-231 cells. **H**, Enlarged view of the indicated regulatory region showing four candidate ZNF816 motif occurrences predicted using JASPAR. **I**, ZNF816 DNA-binding motif from JASPAR. **J**, Schematic of luciferase reporter constructs containing the wild type (WT) sequence or a mutant (MUT) sequence disrupting the predicted ZNF816 motif. **K**, Relative luciferase activities of the indicated WT and MUT reporter constructs. Data in (**D**), (**F**), and (**K**) are presented as mean ± SD for three biological replicates (n=3). Statistical significance in (D, F, and K) was assessed using ordinary one-way ANOVA followed by Tukey’s multiple comparisons test. \*\**p* < 0.01, \*\*\**p* < 0.001 and \*\*\*\**p* < 0.0001.

Network motifs serve as the primary topological building blocks of transcriptional regulatory circuits, coordinating discrete information-processing functions^19^. Among canonical network motif architectures, we identified five prominent classes within our global network (Figure 3C). Systematic enumeration revealed 1,032,312 feedforward loops (Table S2), 708,752 multi-input motifs (Table S3), 374,889 regulator chains (Table S4), 7,932 single-input motifs (Table S5), and 4 multi-component loops, (Table S6), capturing both established and previously uncharacterized regulations (Figure 3C).

Interrogation of single-input network motifs highlighted *ZNF816*, a poorly characterized member of the zinc finger transcription factor family, as a candidate upstream regulator connected to 98 downstream targets. Prominently among these was *CD274*, which encodes the immune checkpoint ligand Programmed Death-Ligand 1 (PD-L1)^20^. Given the central role of PD-L1 in tumor immune evasion, we prioritized the predicted *ZNF816*–*CD274* regulatory axis for experimental validation. Targeted siRNA-mediated knockdown of *ZNF816* led to a marked reduction in *CD274* mRNA levels in both MDA-MB-231 and BT-549 triple-negative breast cancer cell lines (Figures 3D and S3B). Concordant with this transcriptional downregulation, *ZNF816* silencing substantially decreased PD-L1 protein abundance, as confirmed by western blotting, flow cytometric mean fluorescence intensity (MFI), and immunofluorescence microscopy across both cell lines (Figures 3E, 3F, and S3C–S3E). Collectively, these findings establish ZNF816 as a previously unrecognized upstream regulator of *CD274*/PD-L1 expression.

To elucidate the molecular mechanism underlying this transcriptional control, we interrogated publicly available chromatin immunoprecipitation and accessibility datasets. Genome-browser visualization revealed ZNF816 occupancy proximal to the *CD274* transcription start site in HepG2 cells (Figure 3G). This occupied locus coincided with chromatin signatures of active cis-regulatory elements, including enrichment for H3K27ac, H3K4me1, H3K4me3, and accessible chromatin (ATAC-seq) signals in both HepG2 and MDA-MB-231 cells. Notably, despite the close genomic proximity of this ZNF816-bound region to neighboring loci, *ZNF816* knockdown significantly suppressed *CD274* expression without altering the expression of the adjacent gene *PLGRKT* in our HiGPA dataset (Figure S4B), suggesting locus-specific transcriptional regulation.

We next performed JASPAR motif analysis to pinpoint candidate regulatory sites within the ZNF816-occupied region, identifying four putative ZNF816 binding sites surrounding the *CD274* locus (Figures 3H, 3I, and S4A). To test whether these sites are functionally required for *CD274* transcriptional activation, we generated luciferase reporter constructs driven by either wild-type regulatory sequence or sequences carrying targeted mutations at each candidate site. Disruption of site 2 significantly reduced reporter activity relative to the wild-type construct (Figures 3J and 3K), whereas mutations at sites 1, 3, or 4 had no significant effect (Figure S4C). These findings pinpoint site 2 as the functional, ZNF816-responsive cis-regulatory element within this promoter-proximal region. Together, these genetic, transcriptomic, and biochemical data confirm ZNF816 as a direct transcriptional activator of PD-L1, demonstrating the utility of HiGPA and its reconstructed regulatory networks for discovering disease-relevant regulators.

### Perturbation landscape mapping uncovers functional couplings and annotates uncharacterized genes

We next hypothesized that comparing global transcriptional responses across the perturbation compendium could systematically uncover higher-order functional modules. To this end, we analyzed the expression signatures of the 8,119 high-confidence gene perturbations across 4,551 highly variable genes (HVGs), together with 35 siGAPDH control profiles (Figure 4A). Pairwise correlation of these response vectors revealed discrete clusters of perturbations with highly concordant transcriptional programs (Figure 4B). Dimensionality reduction further grouped perturbations associated with shared biological functions and known protein complexes (Figure S5A), providing a high-resolution framework for nominating functionally coupled genes based on phenotypic similarity. Within this functional perturbation landscape, *IK*, *XAB2*, and *AQR* formed a tight, highly correlated cluster, indicating strong phenotypic similarity upon their respective knockdowns (Figures 4C and 4D).

**Figure 4.**
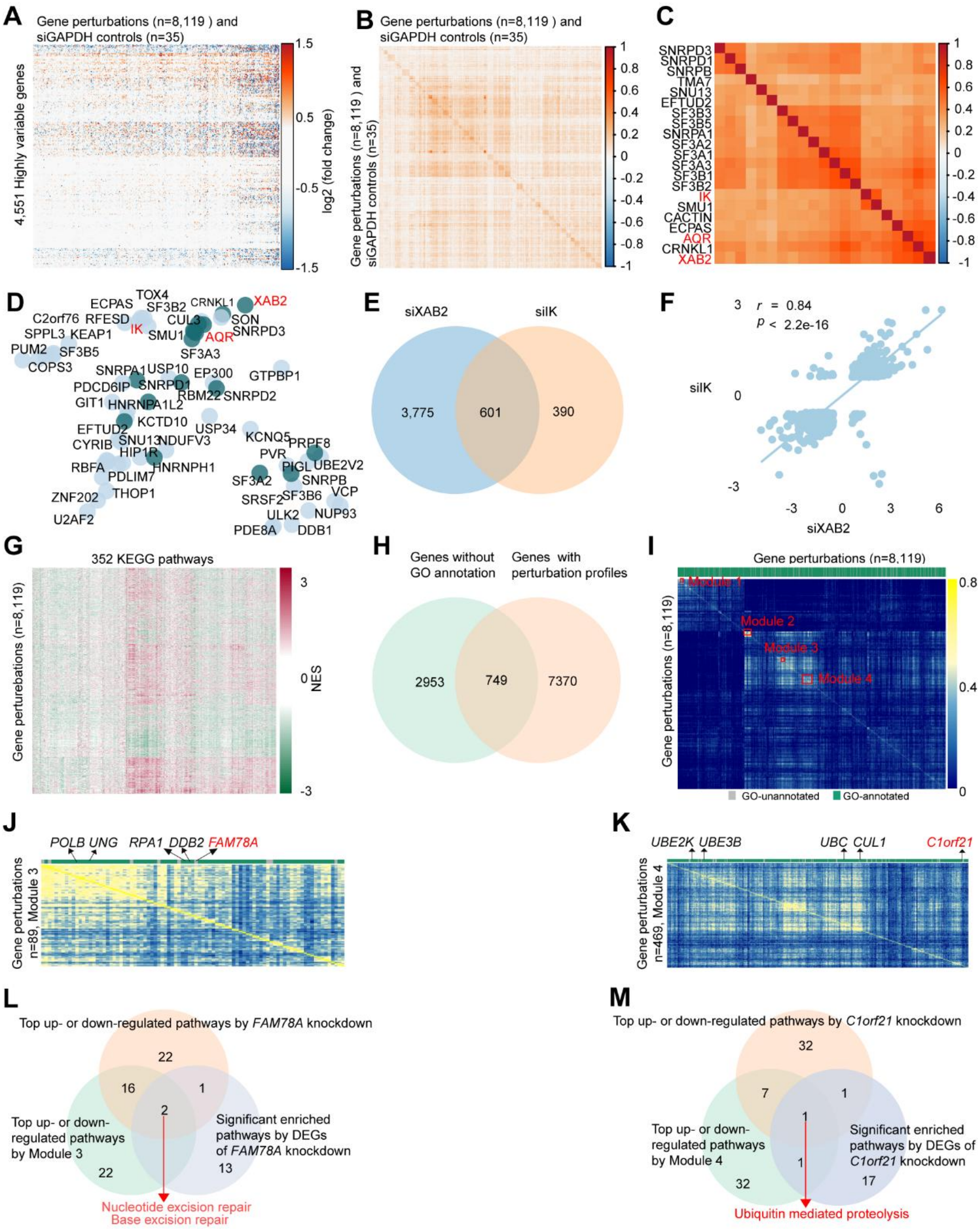
Perturbation landscape mapping uncovers functional couplings and annotates uncharacterized genes. **A**, Heatmap of transcriptional responses across 4,551 highly variable genes (HVGs) for gene perturbations (n=8,119) and siGAPDH controls (n=35). **B**, Pairwise correlation matrix of transcriptional responses among gene perturbations (n=8,119) and siGAPDH controls (n=35), calculated across the 4,551 HVGs. **C**, Enlarged view of 21-gene perturbation cluster identified in (**B**), including *IK*, *XAB2*, and *AQR*, showing highly correlated transcriptional responses. **D**, Enlarged view of the perturbation cluster containing *IK*, *XAB2*, and *AQR* corresponding to Figure S5A. **E**, Venn diagram showing the overlap between DEGs following *IK* and *XAB2* knockdown. **F**, Scatterplot comparing log2(fold change) following *IK* and *XAB2* knockdown for the 601 DEGs shared between the two perturbations. The Pearson correlation coefficients and corresponding *p* value are indicated. **G**, Heatmap of normalized enrichment scores (NESs) for 352 KEGG pathways across 8,119 gene perturbations. **H**, Venn diagram showing the overlap between genes without GO annotations (n=3,702) and genes with perturbation profiles (n=8,119); 749 genes were shared between the two sets. Genes without GO annotation were defined as genes lacking annotations across all three GO domains: molecular function, biological process, and cellular component. **I**, Pairwise correlation matrix of 8,119 gene perturbations based on their NES profiles across the 352 KEGG pathways. Genes are classified according to GO annotation status. **J–K**, Enlarged views of module 3 (**J**) and module 4 (**K**) identified in (**I**), highlighting similarities in pathway-level perturbation profiles among genes within each module. **L–M**, Venn diagrams showing overlap among KEGG pathways associated with module 3 and FAM78A (**L**) or module 4 and C1orf21 (**M**), respectively, as identified by pathway-level perturbation profiles and DEG-based KEGG enrichment analysis. Statistical significance in (**F**) was assessed using two-sided Student’s t test.

*XAB2* (encoding SYF1) and *AQR* (encoding Aquarius) are established components of spliceosome-associated protein assemblies involved in pre-mRNA splicing, and the DNA damage response^21,22^. RED, encoded by *IK*, has also been reported to associate with components of the Prp19-associated spliceosomal machinery^23^, although its functional coupling with *XAB2* has remained less well characterized. Consistent with their proximity in the perturbation similarity map, knockdown of *IK* and *XAB2* resulted in 601 shared DEGs, with strongly correlated transcriptional changes (Pearson *r* = 0.84; Figures 4E and 4F). As a reference for an established functional association, knockdown of *XAB2* and *AQR* yielded 1,490 shared DEGs with concordant expression changes (Figures S5B and S5C), consistent with their known roles in spliceosomal complexes^24^.

To determine whether this transcriptional similarity reflected protein-level associations, we performed co-immunoprecipitation (co-IP) and affinity purification–mass spectrometry (AP-MS) assays. Co-IP experiments confirmed physical associations between RED and SYF1 as well as between Aquarius and SYF1 (Figures S5D and S5E). Subsequent AP-MS identified components of the SYF1-associated spliceosomal machinery among proteins copurifying with RED or Aquarius (Figures S5F and S5G). These findings show how dense, dropout-free phenotypic similarity mapping can accurately nominate macromolecular associations without prior physical interaction data.

Expanding beyond isolated protein complexes, we projected the perturbation responses into a pathway-level feature space using Gene Set Enrichment Analysis (GSEA) across 352 KEGG pathways (Figure 4G, Table S7). To identify poorly characterized genes, we cataloged 3,702 genes lacking annotations across all three Gene Ontology (GO) domains—molecular function, biological process, and cellular component—of which 749 were represented in our perturbation compendium, enabling systematic characterization of their transcriptional responses and potential functional associations (Figure 4H). Pairwise similarity analysis of pathway-level perturbation profiles organized the 8,119 perturbations into distinct functional modules, positioning the 749 GO-unannotated genes alongside functionally characterized genes and providing a framework for inferring their biological roles from shared pathway-response patterns (Figure 4I).

We focused on modules 3 and 4, comprising 89 and 469 gene perturbations, respectively, which exhibited distinct and biologically coherent pathway-response signatures (Figures 4J and 4K). Module 3 was predominantly associated with DNA repair and genome maintenance programs, including base excision repair and nucleotide excision repair, whereas module 4 was dominated by proteostasis pathways, notably ubiquitin-mediated proteolysis (Figures S6A and S6B). Consistent with these signatures, module 3 encompassed established DNA repair factors, including *POLB* and *UNG* (base excision repair) as well as *RPA1* and *DDB2* (nucleotide excision repair)^25–27^. Similarly, module 4 encompassed core components of the ubiquitin–proteasome machinery, including *UBE2K*, *UBE3B*, *UBC*, and *CUL1*^28,29^. Notably, genes lacking GO annotations co-clustered with these characterized regulators, suggesting that shared pathway-level perturbation responses can inform biological roles.

To illustrate this approach, we examined *FAM78A* and *C1orf21* as representative unannotated genes from modules 3 and 4, respectively (Figures 4J and 4K). *FAM78A* clustered with established DNA repair factors, including *POLB*, *UNG*, and *RPA1*, and exhibited a pathway-response signature closely resembling the DNA repair programs of module 3 (Figure 4L). Consistently, independent GSEA of DEGs following *FAM78A* knockdown implicated base excision repair and nucleotide excision repair pathways (Figures S6C and S6D). Conversely, *C1orf21* clustered with ubiquitin-related genes, including *UBE2K* and *CUL1*, within module 4, and its perturbation-induced pathway signature matched the module-level enrichment of ubiquitin-mediated proteolysis, as further supported by DEG-based KEGG enrichment analysis (Figures 4M and S6E). Together, these analyses demonstrate that pathway-level representations of perturbation responses provide a systematic framework for assigning functional context to unannotated genes and generating testable hypotheses across the uncharacterized human genome.

### Integrative analysis of genetic and chemical perturbations expands the druggable proteome

Identifying druggable targets that can be bound by small molecules remains a central objective of chemical biology and drug discovery. We reasoned that integrating our genetic perturbation atlas with chemical perturbation signatures could systematically uncover previously unrecognized drug targets, thereby expanding the druggable proteome. To test this hypothesis, we co-analyzed HiGPA with transcriptomic profiles of Traditional Chinese Medicine (TCM)-derived small molecules from the Chemical-Induced Gene Signature (CIGS) dataset^15^. Across this integrated resource, we scored 698,913 compound–gene pairs, ranking associations by the concordance between compound-induced and knockdown-induced transcriptional profiles (Figure 5A; Table S8). As a pharmacological benchmark, our pipeline recovered a high-ranking association (rank 214, top 0.031%) between lovastatin and *RHOA*, consistent with previous studies showing that lovastatin suppresses RhoA activation by disrupting isoprenoid-dependent RhoA prenylation^30,31^. This recovery supports the sensitivity and reliability of our integrated cross-perturbation framework in capturing known compound–target relationships.

**Figure 5.**
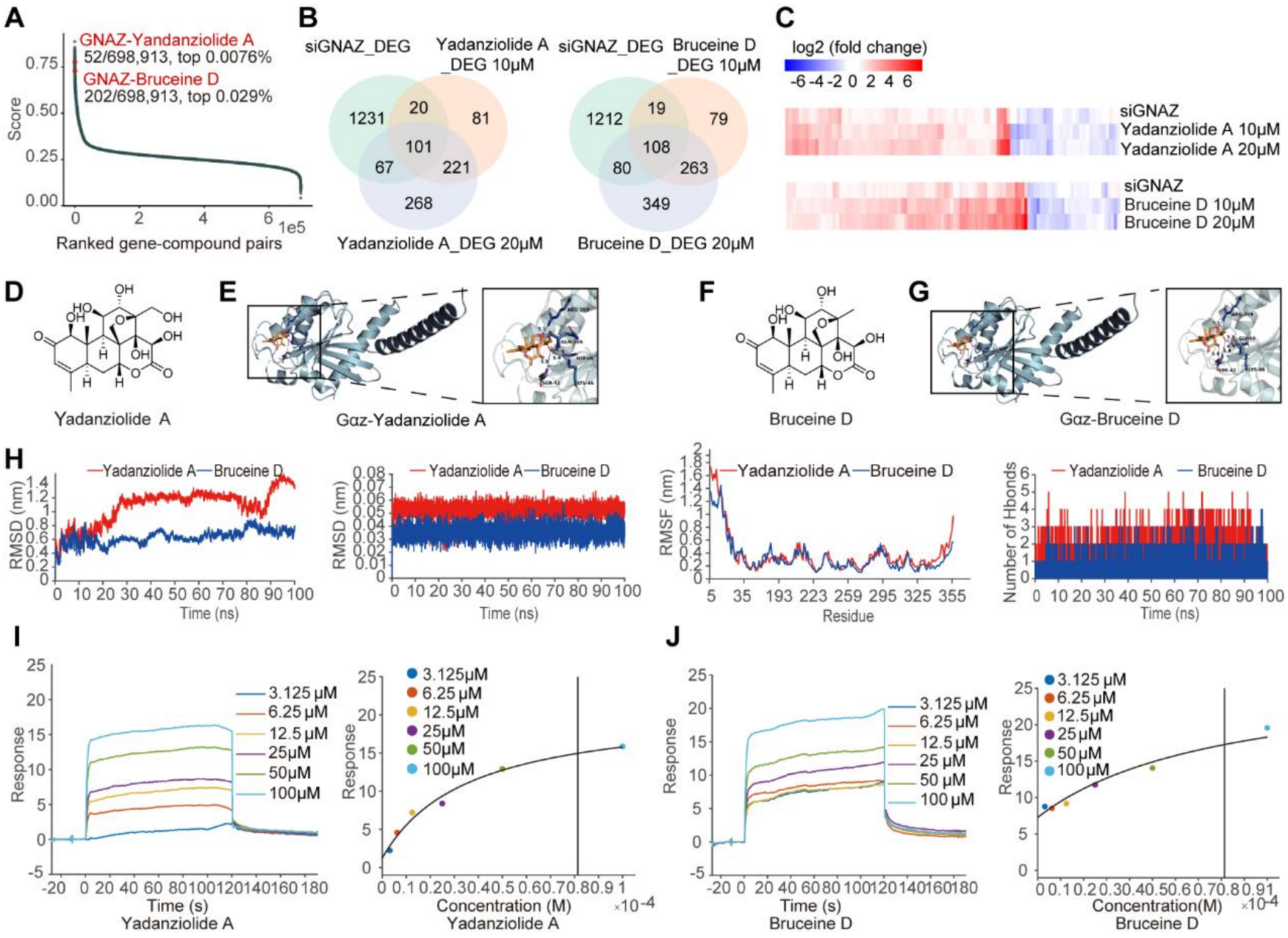
Combination analysis of genetic and chemical perturbations expands the druggable proteome. **A**, Waterfall plot showing the ranked compound-gene associations based on transcriptional concordance between compound treatment and gene knockdown, with *GNAZ*-Yadanziolide A and *GNAZ*-Bruceine D highlighted. **B**, Venn diagrams showing the overlap of DEGs between *GNAZ* knockdown and treatment with Yadanziolide A (left) or Bruceine D (right). **C**, Heatmaps showing the expression changes of the overlapping DEGs identified in (**B**). **D**, Chemical structure of Yadanziolide A. **E**, Predicted binding mode of Yadanziolide A to Gαz protein based on molecular docking. **F**, Chemical structure of Bruceine D. **G**, Predicted binding mode of Bruceine D to Gαz protein based on molecular docking. **H**, 100ns molecular dynamics (MD) simulations of Gαz with Yadanziolide A (red) or Bruceine D (blue), showing protein RMSD. Ligand RMSD, residue RMSF, and number of hydrogen bonds overtime. **I–J**, SPR sensorgrams (left) and steady-state binding affinity curves (right: KD fitting) of Gαz with indicated concentrations (3.125-100 μM) of Yadanziolide A (**I**) and Bruceine D (**J**).

Among the top-ranked novel associations, the structurally related quassinoids Yadanziolide A and Bruceine D were strongly linked to *GNAZ* (ranks 53 and 202; top 0.0076% and 0.029%, respectively), despite the absence of prior drug-target annotations for this G protein subunit (Figure 5A). Yadanziolide A and Bruceine D shared 101 and 108 DEGs, respectively, with *GNAZ* knockdown, displaying highly concordant directional shifts in expression across overlapping targets (Figures 5B and 5C). Furthermore, GSEA revealed significant reciprocal enrichment of *GNAZ* knockdown-upregulated and -downregulated signatures within the transcriptional programs perturbed by both Yadanziolide A and Bruceine D (Figures S7A and S7B). Together, these coherent transcriptional signatures nominate Gαz (encoded by *GNAZ*) as a shared putative target of both natural products.

To delineate the structural basis underlying these predicted interactions, we performed molecular docking against the Gαz structure resolved in complex with the κ-opioid receptor (PDB: 8DZS). Both Yadanziolide A and Bruceine D docked within the canonical GTP-binding pocket of Gαz, yielding favorable calculated binding energies of −6.7 kcal/mol and −7.5 kcal/mol, respectively (Figures 5D-5G). Both ligands engaged shared contact residues within the active site—specifically Gly40, Ser42, Lys46, and Arg209. In addition, Yadanziolide A formed a predicted hydrogen bond with Gln205 via its C13 hydroxymethyl moiety, providing a structural basis for ligand-specific contacts within the conserved nucleotide-binding pocket.

We next performed 100-ns molecular dynamics (MD) simulations to evaluate the stability of the predicted complexes. Both Gαz–Yadanziolide A and Gαz– Bruceine D complexes remained conformationally stable throughout the trajectories, maintaining root-mean-square deviation (RMSF) fluctuations of approximately 0.2 nm between 30 and 80 ns (Figure 5H). Root-mean-square fluctuation (MSF) analysis indicated reduced flexibility and stabilization of residues surrounding the binding pocket upon ligand association. Both complexes maintained dynamic hydrogen-bonding networks across the simulations, with Yadanziolide A exhibiting a higher hydrogen-bonding frequency than Bruceine D, further supporting stable ligand engagement with Gαz. Finally, surface plasmon resonance (SPR) assays provided direct biophysical validation of the predicted interactions, confirming that both Yadanziolide A and Bruceine D bind purified Gαz protein with apparent dissociation constants (*K*_d_) of 55.2 μM and 61.0 μM respectively (Figure 5I). Together, these findings identify Gαz as a direct binding target of these two quassinoids and establish transcriptome-guided chemical–genetic framework as a systematic approach for nominating previously unrecognized druggable proteins.

### High-quality perturbation datasets enhance the predictive fidelity of virtual cell models

Artificial intelligence virtual cell (AIVC)-driven modeling represents a major frontier in computational biology, aiming to simulate complex cellular responses to unseen genetic and chemical perturbations in silico^32^. However, the performance of these predictive neural networks is fundamentally constrained by the quality of their experimental training data. To date, existing models have relied heavily on sparse, zero-inflated scRNA-seq datasets^10^. We therefore systematically evaluated the utility of the dense, less-dropout profiles of 8,119 perturbed genes within HiGPA as a training resource, benchmarking predictive performance across four distinct frameworks: GenePert, Scouter, PerturbMean, and TxPert.

To rigorously test the impact of data density, we first generated in silico downsampled pseudobulk profiles designed to mimic the sparse dynamic range of droplet-based scRNA-seq (Figure 6A). Across all four computational frameworks, prediction performance (measured by the Pearson correlation between predicted and observed transcriptional responses on held-out perturbations) was significantly degraded when models were trained on the simulated sparse profiles compared with those trained on the original, high-density HiGPA matrices (Figure 6B). We next compared total UMI counts per perturbation condition and observed substantially greater molecular sampling depth in HiGPA than in three published single-cell perturbation datasets (Figure 6C). To determine how molecular depth influences perturbation-response prediction, we progressively downsampled HiGPA profiles to 20%, 10%, and 5% of their original UMI counts and evaluated predictive performance across all four frameworks. Each model exhibited progressively reduced prediction accuracy with decreasing UMI depth relative to the full-depth profiles (Figure 6D).

**Figure 6.**
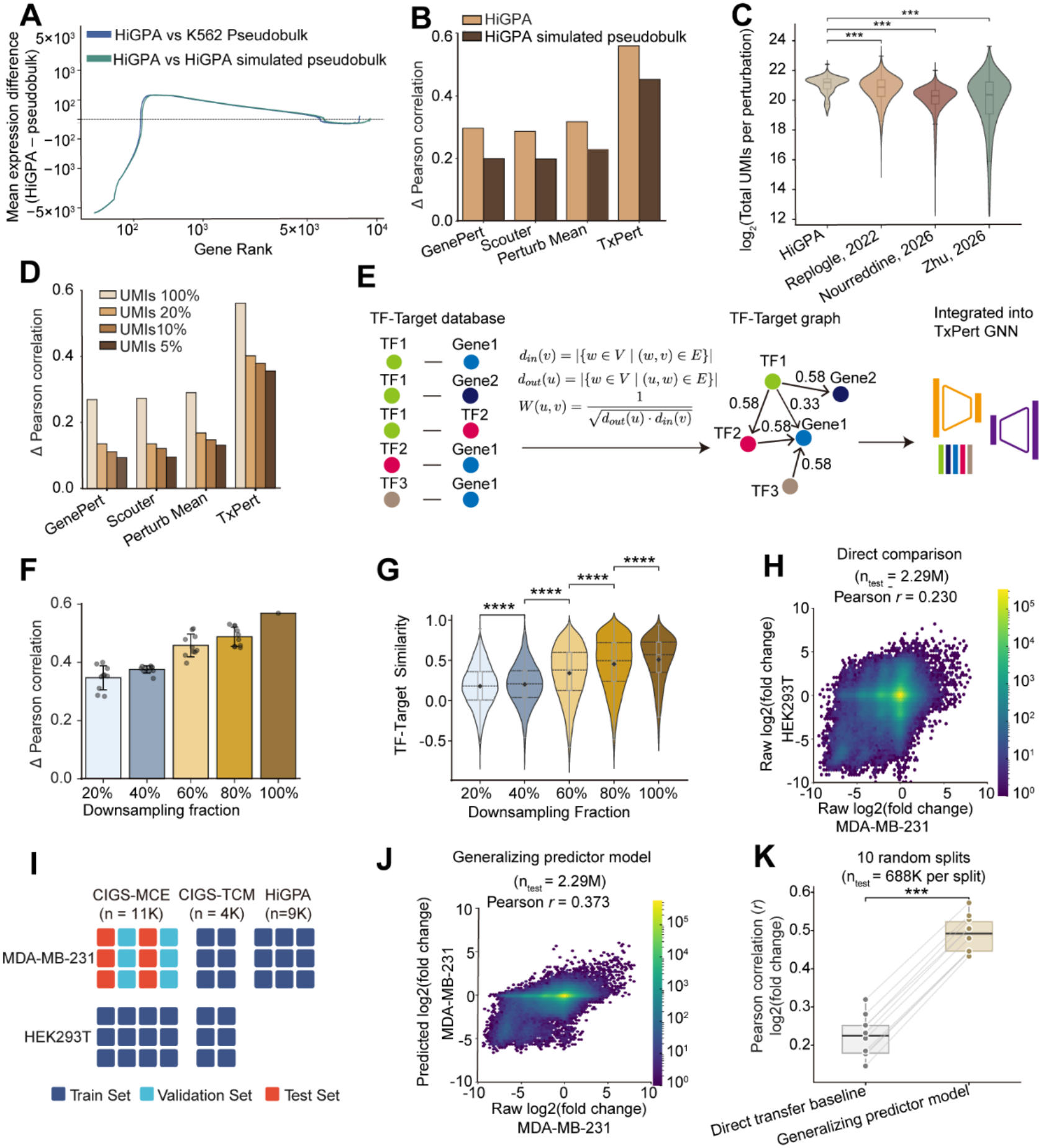
High-quality data enhances fidelity for virtual cell modeling. **A**, Differences in mean expression between HiGPA and K562 pseudobulk, as well as HiGPA and HiGPA-simulated pseudobulk profiles, with genes independently ranked by mean expression within each dataset. **B**, Comparison of predictive performance, measured by Pearson correlation, for GenePerturb, Scouter, PerturbMean, and Txpert using the original HiGPA profiles or HiGPA-simulated pseudobulk profiles. **C**, Distribution of total UMI counts per perturbation across HiGPA and published CRISPRi single-cell perturbation datasets. **D,** Change in predictive performance, measured by Pearson correlation, for GenePerturb, Scouter, PerturbMean, and Txpert after downsampling HiGPA profiles to 20%, 10%, or 5% of their original UMI counts relative to the full-depth profiles (100%). **E**, Schematic of the integration of transcription factor (TF)–target relationships into the Txpert graph neural network (GNN). TF–target relationships are represented as a graph, with edge weights normalized according to the connectivity of the interacting nodes before integration into Txpert. **F**, Change in Pearson correlation between observed and predicted perturbation responses for Txpert + TF-target models trained using 20%, 40%, 60%, 80%, or 100% of the available perturbations. **G,** Distribution of TF–target similarity for models trained using increasing fractions of the available perturbations. **H**, Direct Comparison of raw perturbation-induced log2(fold change) between HEK293T and MDA-MB-231 for held-out perturbations, serving as an unmodeled cross-cell-line baseline. **I**, Data partitioning used for baseline transfer, in which MDA-MB-231 CIGS-MCE profiles were withheld from model training. **J**, Comparison of raw and predicted perturbation-induced log2(fold change) for held-out MDA-MB-231 perturbations using the generalizing model incorporating MDA-MB-231 training data. Color indicates point density. **K**, Paired comparison of Pearson correlations between observed and predicted log2(fold change) for the baseline-transfer and generalizing models under a 30% masking setting. Lines connect results from matched evaluations. Statistical significance was assessed using two-sided Mann–Whitney U test (**C**), two-sided independent Student’s t test (**G**), and two-sided paired Student’s t test (**K**). \*\*\**p* < 0.001, and \*\*\*\**p* < 0.0001.

We further examined the effects of perturbation coverage and prior regulatory knowledge on predictive performance. HiGPA encompassed a broader set of profiled gene perturbations than the published single-cell perturbation datasets examined (Figure S8A). To incorporate prior regulatory knowledge, we constructed a transcription factor (TF)–target regulatory network using RegNetwork 2025^33^ and integrated its topology into the TxPert architecture (Figure 6E). Incorporating TF–target relationships improved prediction accuracy relative to the baseline TxPert model without regulatory priors (Figure S8B). Moreover, increasing the fraction of available perturbations used for training progressively both improved overall prediction performance and significantly enhanced the recovery of TF–target relationships (Figures 6F and 6G).

Finally, we evaluated a central challenge for virtual cell models: cross-context generalizability. We tested whether a model trained primarily on HiGPA genetic perturbations could accurately predict transcriptional responses in an independent, unseen chemical-induced gene signature (MCE) dataset derived from MDA-MB-231 cells. We encoded perturbation identity and biological context using high-dimensional embeddings followed by a multi-layer perceptron (MLP; Figure S8C). This model achieved a Pearson correlation of 0.373 between observed and predicted log_2_ fold change (log_2_ FC), substantially outperforming a baseline cross-cell-line matching approach (Pearson *r* = 0.230; Figures 6H–6J). We next examined whether incorporating context-specific MDA-MB-231 MCE profiles could further improve prediction accuracy. Across 10 independent random samplings, adding a subset of MDA-MB-231 MCE profiles to the training set consistently improved prediction performance on the remaining held-out profiles (Figure 6K). Importantly, models incorporating HiGPA consistently achieved higher prediction accuracy than those trained without HiGPA under the corresponding generalization settings (Figures S8D– S8H), highlighting the value of genome-scale genetic perturbation profiles for cross-context predictive modeling.

Together, these benchmarking analyses demonstrate that the deep molecular coverage, absence of technical dropout, and broad target coverage of HiGPA provide a solid quantitative foundation for training, calibrating, and evaluating AIVC models.

## DISCUSSION

A central goal of modern functional genomics is deciphering the causal, mechanistic architecture of cellular regulatory programs at genome scale. While pooled CRISPR interference (CRISPRi) coupled with single-cell transcriptome sequencing has established a powerful foundation for mapping single-cell heterogeneity and context-specific cellular states^1,7,8^, it faces inherent technical and biological trade-offs. Here, we introduce a non-single-cell genome-scale framework combining arrayed post-transcriptional silencing (siRNA) with targeted multiplexed sequencing (HiMAP-seq). By profiling 9,286 gene targets across 29,449 densely sampled transcriptomes, HiGPA circumvents key limitations of pooled and single-cell screening, providing a high-density reference atlas to advance systems biology, drug discovery, and computational modeling.

The primary technical advance of this platform is its quantitative fidelity and resulting yield of high-confidence perturbation signatures. In conventional poly-A capture-based droplet scRNA-seq, molecular sampling is distributed across millions of individual cells, yielding high mathematical sparsity and pervasive technical dropout^34^. Even recent probe-based single-cell Perturb-seq efforts that improve transcript sensitivity require profiling tens of millions of cells and subsequently collapsing them into pseudobulks for differential expression analysis^8^. Biologically, the prolonged culture windows (6–14 days) required for lentiviral dCas9 selection cause cells carrying core-essential, apoptotic, or growth-arresting perturbations to undergo strong negative selection, depleting them from the pool prior to capture^1^. Consequently, despite targeting the expressed genome, existing pooled screens typically roughly 1,600 to 2,000 strong perturbation signatures per cellular context ^1,7,8^. By utilizing targeted arrayed profiling in discrete wells, HiGPA directs ∼92% of sequencing reads to informative protein-coding genes, reduces sample-level zero-inflation to 18.71%, and captures acute transcriptional consequences of lethal gene depletion within a 72-hour transient knockdown window. Notably, only 1 of 1,767 targeted common essential genes was lost during quality-control filtering in HiGPA, preserving the acute transcriptional consequences of lethal gene depletion. Together, these quantitative advantages enabled the recovery of high-confidence signatures for 8,119 perturbed genes within a single cell line, roughly fourfold higher than existing pooled single-cell atlases, establishing a deeply sampled perturbation resource previously unavailable to the field.

Using this high-quality dataset, we mapped intricate regulations and functional couplings that are easily obscured by sparse measurements. The strong transcriptional concordance between *IK* and *XAB2* knockdown signatures accurately predicted a physical association between their encoded proteins, RED and SYF1. Although both proteins are linked to the broader Prp19/NTC-associated spliceosomal machinery, identifying their tight functional coupling strictly through unbiased phenotypic similarity mapping underscores the ability of dense perturbation profiling to nominate macromolecular assemblies without prior biochemical interaction data^23^. Extending this framework to the pathway level, hierarchical clustering positioned 749 GO-unannotated genes into coherent functional modules, assigning factors such as *FAM78A* to DNA repair pathways and *C1orf21* to ubiquitin-mediated proteolysis, and providing a systematic basis for generating testable hypotheses across uncharacterized regions of the human genome.

Furthermore, integrating our genetic knockdown signatures with transcriptional profiles of 1,865 traditional medicine-derived compounds from the CIGS dataset established a scalable pipeline for target identification. Ranking compound–gene associations by transcriptional concordance uncovered Gαz as a previously unrecognized protein target of the quassinoid natural products Yadanziolide A and Bruceine D. This transcriptome-guided prediction was supported by molecular docking and MD simulations indicating stable binding within the GTP-binding pocket, and was confirmed by SPR biophysical assays demonstrating direct interaction. Although these mid-micromolar affinities represent initial hits from a relatively compact natural-product library and will require medicinal chemistry optimization as well as cellular target-engagement validation, our findings illustrate how combining genetic and chemical perturbation transcriptomics provides a generalizable framework for identifying molecular targets of poorly annotated small molecules.

Crucially, our study defines key data requirements for developing next-generation AIVC models. While recent genome-scale Perturb-seq studies have highlighted the potential of perturbation atlases for virtual cell modeling^7,8^, deep-learning perturbation models trained on sparse single-cell data remain constrained by stochastic sampling noise and limited target recovery. By systematically benchmarking four architectures (GenePert, Scouter, PerturbMean and TxPert), we show that predictive accuracy scales monotonically with both molecular sequencing depth and perturbation coverage, and that models trained on dense HiGPA matrices consistently outperform those trained on simulated sparse profiles. While our cross-context prediction framework achieved notable improvement (Pearson *r* = 0.373) over baseline matching, building a broadly generalizable virtual cell will require combining deep, dropout-less perturbation datasets like HiGPA with multi-modal readouts (such as chromatin accessibility and proteomics) across diverse cellular lineages.

To our knowledge, HiGPA is the first non-single cell genome-wide perturbation atlas. HiGPA stands on its own as a high-quality functional genomics resource. Meanwhile, HiGPA and pooled CRISPRi–scRNA-seq perturbation atlases are mutually complementary resources, with each approach optimized for distinct experimental questions. Pooled single-cell Perturb-seq uniquely reveals how perturbations reshape the distribution of cell states, uncovering incomplete penetrance, stochastic chromosomal instability, lineage bifurcations, and intronic post-transcriptional regulation. Conversely, arrayed siRNA–HiMAP-seq provides uniform, deep coding-transcript quantification with minimal dropout, preserves acute signatures of growth-essential genes within a 72-hour window, and seamlessly aligns with arrayed chemical libraries for systematic drug-target discovery.

## Limitations of the study

Several limitations of this study warrant consideration. First, synthetic siRNAs are inherently susceptible to sequence-dependent, microRNA-like seed off-target effects^35^. While pooling four distinct siRNAs per gene dilutes individual seed effects and avoids the chromatin-spreading knockdown of neighboring genes at bidirectional promoters observed in 7.5%–19% of CRISPRi perturbations^1,8^, residual off-target activity cannot be completely excluded. Second, because HiMAP-seq measures well-level bulk expression using targeted coding-gene probes, it does not capture single-cell heterogeneity or non-coding/intronic RNA dynamics, making it complementary to rather than a replacement for single-cell Perturb-seq. Third, HiGPA was constructed in a single triple-negative breast cancer cell line (MDA-MB-231). Because gene regulatory networks undergo substantial lineage- and state-specific rewiring, profiling additional various cell types will be essential for accurately distinguishing universal core regulatory circuits from context-specific programs. Despite these limitations, HiGPA provides a high-quality atlas for decoding human gene regulation and rigorously benchmarking AIVC architectures.

## METHODS

### Cell culture

MDA-MB-231, BT-549, HepG2, and HEK293T cells were obtained from ATCC (USA), and MDA-MB-231-EGFP cells were obtained from Ubigene Biosciences (China). MDA-MB-231, MDA-MB-231-EGFP, and BT-549 cells were cultured in RPMI 1640 medium (Gibco, USA), whereas HepG2 and HEK293T cells were cultured in DMEM medium (Gibco, USA). All media were supplemented with 10% fetal bovine serum (ExCell, China) and 100 units/mL penicillin and streptomycin. Cells were maintained at 37°C in a humidified incubator with 5% CO2.

### Genome-scale arrayed siRNA-mediated gene knockdown

Genome-scale arrayed gene silencing was conducted using a high-throughput, automated reverse-transfection platform in 384-well plate format. The library targeted 9,286 genes using a pooled siRNA strategy (four distinct siRNAs per gene; Dharmacon, USA), alongside a non-targeting negative control siRNA (siNC; GenePharma, China), and a positive control siRNA targeting *GAPDH* (siGAPDH; Dharmacon, USA). For experiments using MDA-MB-231-EGFP cells, an siRNA targeting *EGFP* (EGFP-siEGFP; GenePharma, China) and a non-targeting negative control siRNA (EGFP-siNC) were included as additional positive control. Each 384-well assay plate incorporated internal quality controls, including 10 replicate wells of siNC and 6 replicate wells each of siGAPDH and siEGFP.

Automated liquid handling was performed using an Agilent Bravo NGS workstation (Agilent Technologies, USA). Briefly, 5 μL of siRNA stock (150 nM working concentration) was dispensed into individual wells of 384-well plates. DharmaFECT1 transfection reagent (Dharmacon, USA) was diluted in Opti-MEM, incubated for 5 min at room temperature, and added at 5 μL per well to complex with the siRNAs. Following a 30 min incubation at room temperature for lipoplex formation, MDA-MB-231 or MDA-MB-231-EGFP cells were seeded at 2,500 cells per well in 20 μL of complete growth medium, yielding a final siRNA working concentration of 25 nM per well.

The complete screen encompassed 35 unique master 384-well siRNA library plates evaluated across 104 assay plates. Each master library plate was screened in biological triplicate across independent transfection runs, with 34 master plates successfully assayed in triplicate (34 × 3 = 102 plates) and 1 master plate assayed in duplicate (1 × 2 = 2 plates) following technical exclusion of one replicate plate during quality control. Cells were incubated for 72 h at 37°C under 5% CO2 prior to cell lysis and downstream processing.

### Live-cell imaging and quantification of relative cell abundance

At 72 h after siRNA reverse transfection, MDA-MB-231 cells cultured in 384-well plates (NEST Biotechnology, China) were imaged using an Incucyte live-cell imaging system (Sartorius, Germany) equipped with a 10× objective. A single central field of view was acquired from each well under identical imaging conditions across three replicate plates. Each field of view covered approximately 2.26 mm² (1.75 × 1.29 mm), corresponding to 20.5% of the nominal growth surface area of each well (11 mm²).

Cell numbers were quantified using the automated Object Count function in Incucyte software (2022 version), with identical segmentation and object recognition parameters applied across all samples. The resulting counts represented cell abundance within the sampled field of view rather than the entire well.

To account for inter-plate variability, cell counts for each gene knockdown were normalized to the mean cell count of the non-targeting siRNA controls (siNC) on the corresponding replicate plate^36^. The normalized values were averaged across replicates to obtain the mean relative change in cell number for each gene perturbation. Genes were subsequently ranked according to these values to systematically assess the effects of individual gene knockdowns on relative cell abundance.

### HiMAP-seq library preparation and sequencing

Following 72 h of siRNA-mediated gene knockdown, culture medium was removed and cells were lysed directly in 384-well plates. HiMAP-seq was performed as previously described^15^ to profile gene expression following siRNA-mediated gene knockdown. Specifically, a 13 μL aliquot of each cell lysate was transferred to a fresh 384-well PCR plate and combined with a hybridization mixture containing gene-specific probe pairs, oligonucleotide N-index, oligonucleotide C-oligo, streptavidin-coated magnetic beads, biotin-oligo-dT, and binding buffer. Plates were incubated at 65°C for 5 min, followed by hybridization at 45°C for 24 h.

Following hybridization, plates were placed on a 384-well magnetic separator and the supernatant was removed. Beads were resuspended in wash buffer, and samples from individual wells were pooled into a single tube. Unless otherwise indicated, liquid-handling steps were performed using an Agilent Bravo NGS workstation. Pooled magnetic beads were washed twice and resuspended in a ligation mixture containing T4 DNA ligase (Thermo Fisher Scientific, USA). Ligation was performed at 37°C for 60 min, after which the supernatant was carefully aspirated. Following an additional wash, beads were resuspended in DEPC-treated water and heated at 65°C for 5 min to elute the ligation products.

Approximately 60 μL of eluted product was amplified using KOD-Plus-Neo high-fidelity DNA polymerase (TOYOBO, Japan) via two-step PCR: initial denaturation at 94°C for 2 min, followed by 15 cycles of 98°C for 20 s and 65°C for 40 s. PCR products were purified using a PCR Purification Kit (Foregene, China), and DNA concentrations were quantified using a Qubit dsDNA HS assay kit (Thermo Fisher Scientific, USA). Sequencing libraries were prepared and subjected to paired-end 150-bp sequencing on an Illumina NovaSeq 6000 platform (Berry Genomics, China), with an average sequencing depth of 2 million reads per sample.

### HiMAP-seq data processing and quantification

HiMAP-seq sequencing data were processed using an automated Snakemake pipeline incorporating quality control, alignment, gene annotation and unique molecular identifier (UMI) deduplication. Prior to alignment, cell barcodes and UMIs were extracted from raw FASTQ reads using UMI-tools (v.1.1.2) (umi_tools extract)^37^. Processed reads were mapped to the reference genome using STAR (v.2.7.10a)^38^ with default parameters, enforcing strict unique alignment by filtering out multi-mapping reads (--outFilterMultimapNmax 1).

Coordinate-sorted BAM files generated by STAR were annotated using featureCounts (v2.0.3) from the Subread package against a matching custom reference annotation file (.gtf), defining the 18,747 targeted gene features. Assigned gene identifiers (XT tag) and assignment statuses (XS tag) were appended directly to the BAM alignment records. Annotated BAM files were coordinate-sorted and indexed using SAMtools (v.1.15)^39^. Gene-level UMI counts per sample barcode were quantified using UMI-tools (umi_tools count --per-gene --gene-tag=XT --assigned-status-tag=XS --per-cell --wide-format-cell-counts). Resulting sample-by-gene count matrices were exported as compressed tab-separated value files (.tsv.gz) for downstream normalization and bioinformatic analysis.

### Comparison of molecular sampling depth in relation to gene essentiality

To assess fitness-associated sampling bias, total UMI counts per gene perturbation were obtained from HiGPA and the published single-cell CRISPRi perturbation dataset from Nourreddine et al. (2026). Gene essentiality was quantified using the mean CRISPR gene-effect score across all cancer cell lines in DepMap (26Q3 release; CRISPRGeneEffect.csv; https://depmap.org/portal/data_page/?tab=allData). Targeted genes were ranked according to their mean gene-effect scores, and total UMI counts per perturbation were plotted against the corresponding gene ranks. Linear regression was performed separately for each dataset to evaluate the relationship between molecular sampling depth and gene essentiality.

### Sample quality control and filtering

A multistep quality-control procedure was applied to the HiGPA dataset. Samples with low sequencing depth were identified from the distribution of log2-transformed total UMI counts; samples falling below the lower outlier threshold of *Q*_1_ − 1.5 × *IQR* (where *IQR* = *Q*_3_ − *Q*_1_ ; corresponding to 508,804 UMIs) were excluded. An additional EGFP-positive cell samples were excluded from the final HiGPA dataset.

For the initial sample-level assessment of siRNA-mediated knockdown, expression of the targeted gene in each perturbation sample was compared with the mean expression of that gene in plate-matched siNC controls. Samples in which target-gene expression exceeded 70% of the plate-matched siNC mean, were also removed. The retained perturbation and siNC samples were used for subsequent differential expression analyses.

### Assessment of replicate concordance

Replicate concordance was evaluated using genes robustly detected across replicate samples. For each perturbation condition, genes with UMI counts ≥1 in all corresponding replicate samples were identified, and the intersection across conditions yielded 5,102 genes used for correlation analysis. For perturbations represented by at least two replicate samples, pairwise Spearman correlation coefficients were calculated across these genes, and the 75th percentile of pairwise correlations was used as the replicate concordance score, following the general distil_cc_q75 framework established for the L1000 data^40^. To generate a background distribution, 9,372 pairs of samples from different perturbation conditions were randomly selected (random seed = 123), and Spearman correlations were calculated across the same 5,102 gene expression space.

### Differential expression analysis

Differential expression analysis was performed independently for each experimental plate using DESeq2 (v1.42.0)^41^. For each gene perturbation, retained siRNA-treated samples were compared with plate-matched siNC controls. Size factors were estimated using DESeq2, and log_2_ FC and statistical significance were obtained using the Wald test. DEGs were defined as *p* < 0.05 and |log_2_ FC| > log_2_(1.5). On-target knockdown efficiency for each gene perturbation was calculated from the DESeq2-derived log_2_ FC of the targeted gene as: Knockdown Efficiency (%) = (1 − 2^*log*_2_*FC*^) × 100.

### Selection of perturbations with robust transcriptional responses

Gene perturbations were retained for downstream analysis based on both on-target knockdown efficiency and the extent of the transcriptional response strength. Perturbations were required to exhibit an on-target knockdown efficiency of ≥30% and to induce ≥100 DEGs under the criteria defined above. Of 9,286 profiled gene perturbations, 8,119 met both criteria and were retained for subsequent analyses.

### Gene regulatory network (GRN) analysis

A directed gene regulatory network was constructed from perturbation-induced differential expression profiles. For each of the 8,119 retained gene perturbations, a directed edge was assigned from the perturbed gene to each DEG identified following its knockdown; self-edges were excluded. Regulatory direction was inferred from the knockdown response: decreased expression of a downstream gene following knockdown of the perturbed gene was interpreted as positive regulation (activation), whereas increased expression was interpreted as negative regulation (inhibition).

To provide independent support for perturbation-derived regulations, we integrated RNA-seq expression profiles from 1,086 primary breast invasive carcinoma (BRCA) tumors in The Cancer Genome Atlas (TCGA)^42^. Pairwise Pearson correlation coefficients were calculated across primary tumor samples, and perturbation-derived edges were retained when the direction of the TCGA expression correlation was concordant with the inferred regulatory direction and the absolute Pearson correlation coefficient was ≥0.1.

To assess overlap with previously reported gene-gene regulations, Interactions were retrieved from the Drug Repurposing Knowledge Graph (DRKG)^18^, converted from Entrez Gene IDs to gene symbols using org.Hs.eg.db, and compared with the reconstructed network after treating gene pairs as direction-independent pairs.

### Quantification of informative sequencing read fraction

To compare the proportion of sequencing reads contributing to gene expression quantification, we evaluated HiGPA alongside published Perturb-seq databases from Replogle et al. Given the distinct sequencing and read-assignment strategies, informative reads were defined separately for each platform. For HiGPA, informative reads were defined as sequencing reads successfully mapped and unambiguously assigned to gene-specific probes. For the Perturb-seq datasets, informative reads were defined as reads aligned to the reference genome and unambiguously assigned to annotated genes. Reads that failed to map to their respective references or could not be uniquely assigned to a gene were excluded. The informative read fraction was calculated as the number of successfully assigned reads divided by the total number of reads for each sample. These fractions were subsequently compared across datasets to assess the proportion of sequencing output contributing to gene expression quantification.

### Zero-value analysis

Explicitly annotated non-gene controls were excluded. Gene entries were identified by Ensembl ID; entries sharing an ID were considered detected when any corresponding entry had a value >0. Entries without a valid Ensembl ID were retained under their original names. Within each dataset, entries detected in at least 5% of samples or cells were retained. Zero fractions were calculated per sample or cell across retained entries and, in parallel, per retained entry across samples or cells. Density curves were generated by Gaussian smoothing over the 0-1 range.

### Comparison of common essential gene retention across perturbation datasets

Common essential genes were obtained from the 26Q3 release of DepMap (CRISPRInferredCommonEssentials.csv; https://depmap.org/portal/data_page/?tab=allData). This reference gene set was intersected with the genes targeted in HiGPA and two published genome-scale single-cell genetic perturbation studies encompassing primary human CD4⁺ T cells^8^, and human induced pluripotent stem cells^7^ to identify targeted common essential genes represented in each dataset. For the primary human CD4⁺ T cell dataset, the analysis was restricted to profiles obtained from four donors under the 48 h stimulation condition (Stim48hr). To assess the impact of quality-control filtering on the retention of targeted common essential genes, we identified perturbations excluded during initial data preprocessing based on total UMI counts (<508,804) for HiGPA or the number of profiled cells (<25) for the single-cell perturbation datasets^1^. For each dataset, the exclusion rate was calculated as the number of targeted common essential genes removed during filtering divided by the total number of essential genes targeted before filtering, respectively.

### Identification of network motifs

Network motifs were identified from the reconstructed directed network using graph-based algorithms implemented in R with igraph, data.table, and sparse-matrix operations. Five classes of motifs^19^ were examined:

Feedforward loops: Three-node feedforward motifs comprising a master regulator (A) targeting an intermediate regulator (B) and a common target (C), alongside regulation from B to C.

Multi-component loops: Directed cyclic pathways of length three identified via depth-first graph traversal.

Multi-input motifs: Triplets of distinct regulators sharing exactly five common target genes all regulated in the identical directions, identified via optimized sparse incidence matrix multiplication.

Regulator chains: Hierarchical regulatory cascades originating from source regulators (in-degree = 0) down to terminal non-regulating genes (path length up to 5).

Single-input motifs: Regulators controlling multiple common downstream target genes without reciprocal feedback edges.

### Selection of highly variable genes (HVGs)

HVGs were selected using three complementary criteria: (1) for each retained perturbation, the 100 genes with the largest |log_2_ FC| were identified, and their union across perturbations was taken; (2) genes classified as differentially expressed in at least 50 perturbation conditions were selected; and (3) genes with expression variance across samples at or above the median variance of all quantified genes were retained. The intersection of these three gene sets yielded 4,551 HVGs used for downstream perturbation-response analyses.

### Perturbation-response similarity analysis

Filtered HVG matrices were scaled and subjected to Principal Component Analysis (PCA). The top 5 principal components served as input for nonlinear dimensionality reduction using t-distributed Stochastic Neighbor Embedding (t-SNE; Rtsne, perplexity = 30), followed by k-means clustering (k = 100). Functional clusters were biologically annotated by mapping to mammalian protein complexes from the CORUM database (retaining complexes with ≥2/3 subunit coverage in the library and coverage ratios ≥0.3).

### Pathway-level perturbation analysis

KEGG pathway analyses were performed using clusterProfiler^43^. Over-representation analysis of DEGs was performed using enrichKEGG, considering pathways containing 10–500 genes with p <0.01 used as the significance threshold. GSEA was performed for each retained gene perturbation using *gseKEGG*, and normalized enrichment scores (NESs) were used to represent the direction and magnitude of pathway-level transcriptional responses. Resulting NES values were assembled into a pathway-by-perturbation matrix, with missing values set to zero.

Pairwise correlations between perturbations were calculated from their pathway-level NES profiles. Hierarchical clustering of the resulting correlation structure was performed using Ward’s minimum-variance method (ward.D2), and dendrograms were partitioned using cutree to define functional modules.

### Identification of genes lacking Gene Ontology (GO) annotation

Genes lacking GO annotation were identified based on GO annotations from the GO database^44,45^ across all three major domains: molecular function, biological process, and cellular component. Genes without annotation in any of the three domains were classified as GO-unannotated. A total of 3,702 genes in the GO database met this definition, of which 749 were represented among the 8,119 retained gene perturbations.

### Traditional Chinese Medicine (TCM)-derived compound-gene connectivity

TCM compound-induced transcriptional profiles were obtained from the CIGS dataset for MDA-MB-231 cells treated with compounds at 10 or 20 μM^15^. Compound–gene connectivity was evaluated independently at each concentration by comparing compound-induced transcriptional signatures with the fold-change profiles of the 8,119 retained gene perturbations in HiGPA, restricted to genes represented in both datasets.

For each compound-induced transcriptional profile, upregulated (log₂FC > log₂(1.5), p < 0.05) and downregulated (log₂FC < −log₂(1.5), p < 0.05) DEGs were ranked by decreasing and increasing log₂FC, respectively. Up to 50 genes from each direction were selected to construct directional query signatures.

Connectivity was quantified using a Mann-Whitney *U* test following the SigCom LINCS framework^46^, evaluating the relative ranks of query genes within each reference HiGPA signature. Separate *U* tests were performed for the up- and downregulated query gene sets, and statistics were converted to standardized Z-scores using the normal approximation with continuity correction. Signs were oriented such that positive values indicate concordance between the compound-induced response and the corresponding gene-knockdown responses. The overall connectivity score for compound c and gene perturbation g was calculated as: 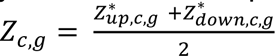, where *Z*\**_up_* and *Z*\**_down_* denote the direction-adjusted Z-scores for up- and downregulated query signatures, respectively. Compound–gene pairs were ranked in descending order of *Z_c_*_,*g*_ independently within the 10 and 20 μM TCM-CIGS datasets, and the top 200 gene perturbations for each compound at each concentration were retained.

For each retained compound–gene pair, transcriptional concordance was further quantified over genes shared between the HiGPA and CIGS using two Pearson correlation metrics: (i) *r_G_*, calculated across DEGs identified following gene knockdown; and (ii) *r_C_*, calculated across DEGs identified following compound treatment. Each metric (*Z*, *r_G_*, *r_C_*) was independently min–max normalized within each concentration-specific dataset: 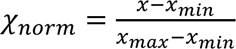 The three normalized metrics were equally weighted to compute a concentration-specific composite score: 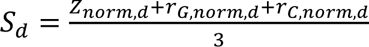, where d denotes the compound concentration (10 or 20 μM).

To prioritize relationships reproducible across both concentrations, pairs retained at both 10 and 20 μM were scored using the geometric mean: 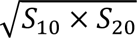. For pairs retained at only one concentration, the available concentration-specific score was multiplied by a penalty factor of 0.6: *S_final_* = 0.6 × *S_d_*. Compound–gene pairs were ranked in descending order of *S_final_* for target prioritization

### In silico simulation of dynamic ranges and sequencing depth downsampling

Raw count matrices were filtered for low-expression genes and normalized to counts per million (CPM). To characterize dynamic ranges across different sequencing protocols, genes within each profile were independently sorted in descending order of their normalized expression. Based on these rank-abundance profiles, HiGPA expression values were proportionally scaled to construct a simulated pseudobulk dataset matching the expression distribution of the reference scRNA-seq pseudobulk.

To investigate the impact of sequencing depth on model performance, total library sizes per perturbation were calculated by summing raw UMIs and evaluated using log2-transformed values. To simulate conditions of library sparsity, the original UMI count matrices were randomly downsampled to 20%, 10%, and 5% of their original counts. Three deep-learning perturbation models (GenePert, Scouter, and TxPert) alongside a mean-response baseline (PerturbMean) were benchmarked across both the simulated dynamic range datasets and the downsampled sparse matrices. Predictive accuracy was quantified using the Pearson correlation (and ΔPearson correlation) between the predicted and observed perturbation responses.

### Integration of prior regulatory networks via Graph Neural Networks

To incorporate prior biological knowledge into the perturbation prediction model, we constructed a directed transcription factor (TF)–target regulatory graph using validated interactions derived from the RegNetwork database. In this graph structure, nodes *V* represent individual genes or TFs, and edges *E* denote directed regulations. To mitigate the statistical bias from densely connected hub genes, edge weights were normalized node degrees: let *d_in_*_(*v*)_ = |{*w* ∈ *V*|(*w*, *v*) ∈ *E*}| denote the in-degree of target node v, and *d_out_*_(*u*)_ = |{*w* ∈ *V*|(*u*, *v*) ∈ *E*}|denote the out-degree of source node u. For each directed edge (u, v), the normalized by edge weight was defined as 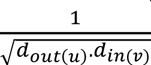. The weighted TF–target graph was subsequently integrated into the TxPert Graph Neural Network (GNN) framework to leverage explicit regulatory dependencies.

### Task-specific routing network for generalized perturbation modeling

Let *c*, *p*, and *r* denote the categorical inputs for cell context, perturbation identity, and target readout, respectively. Each categorical variable was projected into a dense latent space and concatenated into a unified feature vector:*x* = *E_c_*(*c*) ⊕ *E_p_*(*p*) ⊕ *E_r_*(*r*), where *E_c_* and *E_r_* were standard embedding functions, *E_p_* was an embedding-bag function with mean pooling for robust combinatorial perturbation handling, and ⊕ denotes the vector concatenation operation. To adapt this representation for cross-modality tasks, we implemented a dynamic dual-head routing mechanism. Given a specific task identifier *t* (*t* = 0 for genetic perturbation tasks, *t* = 1 for chemical perturbation tasks), the predicted fold change *ŷ* was computed as 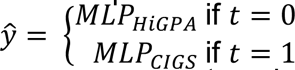, where *MLP_HiGPA_* and *MLP_CIGS_* were independent multilayer perceptron branches comprising fully connected layers, ReLU activations, and dropout regularization. The entire network was trained end-to-end by minimizing mean squared error (MSE) loss 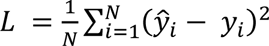 over N samples.

### Quantitative real-time PCR (RT-qPCR)

Total RNA was extracted using a Total RNA Extraction Kit (Vazyme, China) according to the manufacturer’s instructions and reverse-transcribed into cDNA using HiScript II Q RT SuperMix (Vazyme, China). RT-qPCR was performed using ChamQ Universal SYBR qPCR Master Mix (Vazyme, China) on a Bio-Rad CFX Opus 96 system (Bio-Rad, USA). Relative gene expression was calculated using the 2^(−ΔΔCT) method, with *GAPDH* or *β-actin* as the reference gene. Primer sequences are listed in Table S9.

### Western blotting

Cells were harvested and lysed in ice-cold RIPA lysis buffer (Beyotime, China) supplemented with protease and phosphatase inhibitor cocktails. Lysates were clarified by centrifugation at 12,000 × g for 15 min at 4°C, and protein concentrations were determined using a Micro BCA protein assay kit (Cowin Biotech, China). Equal amounts of protein (20 μg per lane) were denatured in 5× SDS sample loading buffer at 95°C for 10 min, resolved by SDS-PAGE on 10% polyacrylamide gels, and electrotransferred onto PVDF membranes (Millipore, USA). Membranes were blocked with QuickBlock Western Blocking Buffer (Beyotime, China) for 20 min at room temperature and incubated overnight at 4°C with primary antibodies, including anti-PD-L1 (1:2000; Proteintech, China). Following three washes with TBST (Tris-buffered saline containing 0.1% Tween-80, membranes were incubated with HRP-conjugated goat anti-mouse secondary antibody (1:5000) for 1.5 h at room temperature. After three washes with TBST, protein bands were developed using an Enhanced Chemiluminescence (ECL) Detection Kit (4A Biotech, China) and imaged on a chemiluminescence imaging system (Sage Creation Science, China). All antibodies, catalog numbers, and dilutions are detailed in Table S10.

### Flow cytometry

Cells were harvested 72 h after siRNA transfection, counted, and aliquoted at 1 × 10^6 cells per sample. Cells were washed and resuspended in PBS containing 1% bovine serum albumin (BSA). To minimize non-specific Fc receptor-mediated binding, cells were incubated with an anti-CD16 blocking antibody for 10 min at room temperature, followed by staining with a FITC-conjugated anti-PD-L1 antibody (Elabscience, China; 1:100 dilution) for 30 min at 4°C in the dark. After staining, cells were washed with 1 mL PBS containing 1% BSA and resuspended in PBS for analysis. An unstained sample processed in parallel served as the blank control to define background fluorescence and the PD-L1-negative population.

Data were acquired on a BD FACSCanto II flow cytometer (BD Biosciences, USA) and analyzed using FlowJo v10 Debris was excluded using forward scatter (FSC-A) versus side scatter (SSC-A), singlets were gated using FSC-A versus FSC-H, and cell-surface PD-L1 expression was quantified as the mean fluorescence intensity (MFI) of FITC.

### Immunofluorescence (IF)

To assess PD-L1 protein levels following siRNA knockdown, MDA-MB-231 and BT-549 cells cultured on glass slides were washed with PBS, fixed with 4% paraformaldehyde for 15 min, and permeabilized with 0.05% Triton X-100 for 10 min. After blocking with PBS containing 5% BSA for 30 min, cells were incubated overnight at 4°C with primary antibody against PD-L1 (1:200; Proteintech, China), followed by an Alexa Fluor 594-conjugated secondary antibody (Thermo Fisher Scientific, USA) for 2 h at room temperature in the dark. Nuclei were counterstained with DAPI (Beyotime, China) for 10 min. Images were acquired on a Zeiss confocal microscope equipped with an Airyscan 2 detector, and fluorescence intensity was quantified using ImageJ.

### Acquisition and visualization of RNA-seq, ChIP-seq and ATAC-seq data

Publicly available RNA-seq data (ArrayExpress accession: E-MTAB-2770)^47^ were retrieved for comparison with HiMAP-seq profiles. To examine the chromatin landscape at the *CD274* locus, publicly available ChIP-seq and ATAC-seq datasets for HepG2 and MDA-MB-231 cells were obtained from ENCODE^48–50^ and the Gene Expression Omnibus (GEO). For HepG2 cells, ENCODE datasets included ZNF816 ChIP-seq (ENCSR905BNO), ATAC-seq (ENCSR399MZE), and ChIP-seq for H3K27ac (ENCSR000AMO), H3K4me1 (ENCSR000APV), and H3K4me3 (ENCSR000DUF). Processed bigWig signal tracks were retrieved for genomic visualization. For MDA-MB-231 cells, ATAC-seq, H3K27ac ChIP-seq, and H3K4me1 ChIP-seq data were obtained from GEO accession GSE72141^51^, using the processed files GSE72141_ATAC-seq.Controlcells.merged.bigWig, GSE72141_H3K27ac.ChIP-seq.Controlcells.merged.bigWig, and GSE72141_H3K4me1.ChIP-seq.Controlcells.merged.bigWig, respectively. H3K4me3 ChIP-seq data were obtained from GEO accession GSE87662^52^ using the processed file GSE87662_MDAL_H3K4me3_Combined.bw. Genomic tracks were visualized using Integrative Genomics Viewer (IGV)^53^ with the hg19 reference genome to assess ZNF816 occupancy, chromatin accessibility, and histone modification patterns at the *CD274* locus.

### Dual-luciferase reporter (DLR) assay

To test whether ZNF816 regulates *CD274* transcription through the predicted binding motif, the human *CD274* regulatory sequence (hg38, chr9:5437493– 5438114) was amplified from genomic DNA and cloned into the pGL3-Promoter vector (Promega, USA) upstream of firefly luciferase to generate the wild-type (WT) reporter plasmid. Site-directed mutagenesis was performed using a Fast Site-Directed Mutagenesis Kit to generate mutant (MUT) reporter plasmids. MDA-MB-231 cells were seeded in 96-well plates at 5,000 cells per well and cultured overnight, then co-transfected with 100 ng of WT or MUT reporter plasmid, 10 ng of pRL-TK Renilla luciferase plasmid, and 25 nM siZNF816 or siNC using Lipofectamine 8000 (Beyotime, China), maintaining constant total nucleic acid across groups. Forty-eight hours after transfection, cells were harvested and luciferase activities were measured using the Dual Luciferase Reporter Gene Assay Kit (Yeasen, China). Firefly luciferase activity was normalized to Renilla luciferase activity and expressed as fold change relative to the WT + siNC control group.

### Plasmid constructs and molecular cloning

Full-length coding sequences were amplified by PCR and subcloned into mammalian expression vectors: human SYF1 into pCMV-MCS-3×HA-Neo (MiaoLingBio, China), human RED into pcDNA3.1-3×Flag-C (YouBio, China), and human AQR into pEGFP-N1 (MiaoLingBio, China). Empty parental vectors served as negative controls. All constructs were verified by Sanger sequencing prior to transfection.

### Co-immunoprecipitation (co-IP)

HEK293T cells were transiently transfected with plasmids encoding FLAG-RED, HA-SYF1, or EGFP-AQR (or empty vector controls) using liposomal transfection reagents according to the manufacturer’s instructions. At 48 h post-transfection, cells were lysed in ice-cold IP lysis buffer (Beyotime, China) supplemented with protease inhibitor cocktail (Boster, China). Lysates were clarified by mild sonication and centrifugation at 12,000 × g for 15 min at 4°C.

Protein A/G Agarose beads (Beyotime, China) were pre-blocked with 5% (w/v) non-fat milk in PBS for 30 min at room temperature and incubated with anti-FLAG (1:50; Proteintech, China anti-HA (1:50; Proteintech, China), anti-GFP (1:50; Proteintech, China), or species-matched control IgG (normal rabbit IgG, 1:50, Cell Signaling Technology, USA; normal mouse IgG, 1:50, Beyotime, China) for 1 h at room temperature with gentle rotation. Clarified lysates were incubated with antibody-conjugated beads for 30 min at room temperature, washed three times with cold PBST (PBS containing 0.1% Tween-20), and eluted by boiling in 1× SDS sample loading buffer (Beyotime, China) at 95°C for 10 min prior to SDS-PAGE and immunoblot analysis.

### Immunopurification (IP) and LC–MS/MS sample preparation

For affinity purification coupled with mass spectrometry (AP-MS), HEK293T cells co-expressing FLAG-RED, HA-SYF1, and EGFP-AQR were lysed in IP lysis buffer containing protease inhibitors. Clarified lysates were incubated with Protein A/G Agarose beads conjugated to the indicated primary antibodies or isotype-matched control IgGs for 30 min at room temperature. After three washes with cold PBST, immunoprecipitated complexes were processed using an On-Bead/In-Gel Mass Spectrometry Sample Preparation Kit (Omicsolution, China) according to the manufacturer’s protocol. Eluted peptides were dried under vacuum, reconstituted in 0.1% (v/v) formic acid in LC–MS-grade water, and subjected to LC–MS/MS analysis.

### Immunoblot analysis

Protein samples from whole-cell lysates or immunoprecipitates were resolved by SDS-PAGE on 8% polyacrylamide gels and electrotransferred onto PVDF membranes (Millipore, USA). Membranes were blocked with 5% (w/v) non-fat milk in TBST (Tris-buffered saline containing 0.1% Tween-80) for 1 h at room temperature and incubated overnight at 4°C with primary antibodies against FLAG (1:5000; Proteintech, China), HA (1:5000; Proteintech, China), or GFP (1:2000; Proteintech, China). After three washes with TBST, membranes were incubated with HRP-conjugated goat anti-rabbit (1:2000; Vazyme, China) or goat anti-mouse (1:2000; Abmart, China) secondary antibodies for 1 h at room temperature. Chemiluminescent signals were developed using an ECL Substrate Kit (4A Biotech, China) and captured on a digital imaging system (Sage Creation Science, China). All antibodies, catalog numbers, and dilutions are listed in Table S10.

### LC–MS/MS

The peptide mixtures were separated using a nanoflow liquid chromatography system (UltiMate 3000 RSLCnano, Dionex, Thermo Fisher Scientific,USA). The nano-LC system was coupled online to an Orbitrap Exploris 480 quadrupole-Orbitrap mass spectrometer (Thermo Fisher Scientific, USA) via a nanospray ion source. A trap and elute method was used to desalt and concentrate the samples while preserving the analytical column. The trap column was a C18 PepMap100 (300 µm × 5 mm, 5 µm particle size), and the analytical column was an Acclaim PepMap 100 (75 µm × 25 cm) (Thermo Fisher Scientific, USA). After equilibrating the column in 4% solvent B (0.1% formic acid in 80% acetonitrile/water (ACN/H₂O)), the samples (2 µL in solvent A) were injected onto the trap column and subsequently eluted onto the C18 analytical column at a flow rate of 300 nL/min using the following gradient: 4% to 8% B, 0–2 min; 8% to 30% B, 2–50 min; 30% to 80% B, 50–56 min; isocratic at 80% B, 56–60 min; 80% to 2% B, 60–60.1 min; and isocratic at 2% B until the 65-minute mark.

All LC-MS/MS data were acquired in Data-Independent Acquisition (DIA) mode. The Orbitrap Exploris 480 was operated with a mass scan range of m/z 300– 950 and a maximum resolution of 120,000. For data analysis, all acquired raw DIA data were imported into the DIA-NN software for high-precision peptide identification and abundance quantification.

### Molecular docking

To investigate the binding modes and affinities of Bruceine D and Yadanziolide A with Gαz (encoded by *GNAZ*), the protein structure (PDB: 8DZS) was retrieved from the RCSB Protein Data Bank. Internal water molecules and native ligands were removed using PyMOL. Three-dimensional structures of Bruceine D and Yadanziolide A were downloaded from PubChem and prepared in AutoDockTools by adding hydrogen atoms and removing water molecules. Molecular docking and binding energy calculations (kcal/mol) were performed using AutoDock Vina, and binding modes were visualized in PyMOL.

### Molecular dynamics (MD) simulations

MD simulations of the Gαz–Bruceine D and Gαz–Yadanziolide A complexes were performed using GROMACS 2022.5. Restrained electrostatic potential (RESP) charges for the small molecules were calculated using ORCA, and hydrogen atoms and General AMBER Force Field (GAFF) topology parameters were generated using Sobtop. Protein–ligand complexes were modeled with the AMBER99SB force field. Systems underwent steepest-descent energy minimization, followed by equilibration under NVT and NPT ensembles for 100 ps each (100,000 steps per phase; temperature and pressure coupling constants of 0.1 ps). Production MD simulations were run for 100 ns with a 2-fs integration time step. Trajectories were analyzed using built-in GROMACS tools for root-mean-square deviation (RMSD), root-mean-square fluctuation (RMSF), and intermolecular hydrogen bonds.

### Surface plasmon resonance (SPR)

Compound–protein binding was quantified by SPR on a Biacore 1K system (Cytiva, Sweden). Purified Gαz protein was immobilized on a CM5 sensor chip (Cytiva, Sweden) after activating carboxyl groups with EDC/NHS for 7 min at 25°C (10 μL/min). Protein in 10 mM sodium acetate buffer (pH 4.5) was injected to reach an immobilization level of 8,000 RU, followed by ethanolamine blocking. Multi-cycle kinetics assays were performed across a concentration series of 3.125, 6.25, 12.5, 25, 50, and 100 μM with DMSO solvent correction at 25°C, a flow rate of 30 μL/min, association time of 120 s, dissociation time of 60 s, and running buffer of PBS containing 5% DMSO. Data were fitted using a 1:1 binding model in Biacore Insight Software.

### Software, visualization, and network implementation

Bioinformatic analyses were performed in R (v.4.3.2). Differential expression analysis was performed using DESeq2 (v.1.42.1), functional enrichment and GSEA analyses using clusterProfiler (v.4.10.1), gene annotation using org.Hs.eg.db (v.3.18.0) and AnnotationDbi (v.1.64.1), network analyses using igraph (v.2.3.3), and dimensionality reduction using Rtsne (v.0.17)^54^. Data manipulation and sparse-matrix operations used dplyr (v.1.1.3), data.table (v.1.16.0), and Matrix (v.1.6.5), as appropriate. Heatmaps and correlation matrices were generated with pheatmap (v.1.0.13), gplots (v.3.3.0), and corrplot (v.0.59), and network visualizations with Cytoscape (v.3.10.4). Additional statistical plots were generated with ggplot2 (v.4.0.2) and ggpubr (v.0.6.2).

### Statistical analysis

Data are presented as mean ± SD unless otherwise indicated. Differences between two groups were assessed using the two-tailed unpaired Student’s t-test or two-sided Mann–Whitney U test, and multiple-group comparisons using one-way ANOVA in GraphPad Prism 10.0. Significance thresholds were set at \**p* < 0.05, \*\**p* < 0.01, and \*\*\**p* < 0.001, and \*\*\*\**p* < 0.0001.

## Supporting information

https://doi.org/10.6084/m9.figshare.35217133

## Acknowledgements

The work was supported by the National Natural Science Foundation of China (Grant No. U26A20585 to D.W.; Grant No. 32525018 to Y.Z.), CACMS Innovation Fund (Grant No. CI2023C027LH to D.W.), and the Hubei Provincial Natural Science Foundation of China (2025AFA051 to Y.Z.). We thank Prof. Xiangdong Fu (Westlake University) for his valuable advice and insightful discussions. We are grateful to Yifeng Gao (Iomics Biosciences) for his assistance with the website development, to Jiawen Wang (Iomics Biosciences) for his assistance with data analysis and to Yuhui Chen (Chengdu University of Traditional Chinese Medicine) for her support in reagents. We also thank Ting Zhang (Innovative Institute of Chinese Medicine and Pharmacy, Chengdu University of Traditional Chinese Medicine) for her technical assistance with mass spectrometry analysis and Qinmei Zhou (Chengdu University of Traditional Chinese Medicine) for her assistance with surface plasmon resonance (SPR) experiments. We acknowledge the Supercomputing Center of Wuhan University for providing the computational resources used to perform the numerical calculations in this study. Some schematics were created with BioRender. And schematic representation of proteins based on the crystal/cryo-EM structures (pdb_00007cli^55^ and pdb_00001wmi^56^).

## Author Contributions Statement

Conceptualization: D.W., Y.Z., J.X.; methodology: Y.W., X.Z., Y.F.L., W.S.; investigation: X.Z., W.S., Y.L., S.L., P.Q., L.X., M.W., C.H., J.L., Y.T., D.M., L.H., Z.X.; data curation: Y.W., Y.F.L., W.S., M.Q., R.X. and Y.Y.L.; formal analysis: Y.W., Y.F.L., M.Q., Y.Y.L., and J.Y.; software: Y.W., X.Z., W.S. and D.W.; validation: X.Z., Y.L., S.L., and L.H.; visualization: Y.W., X.Z., Y.F.L., Y.L., S.L., M.Q., Y.Y.L., and Z.Y.; writing – original draft: Y.W., X.Z., Y.F.L.,Y.L., S.L., and M.Q.; writing – review & editing, all authors; supervision: L.H., D.G., Y.D., J.X., Y.Z., and D.W. ; project administration: L.H., Y.Z., and D.W.; funding acquisition: D.W. and Y.Z..

## Declaration of generative AI and AI-assisted technologies in the manuscript preparation process

During the preparation of this work, the authors used OpenAI’s ChatGPT and Anthropic’s Claude to assist with code debugging and correction, and OpenAI’s ChatGPT and Google’s Gemini to refine sentence formulations and improve the clarity and readability of the manuscript. After using these tools, the authors reviewed and edited the code and manuscript content as needed and take full responsibility for the content of the published article.

## Data availability

Code and raw data are available via D.W.

## Supplemental Figures

**Figure S1.**
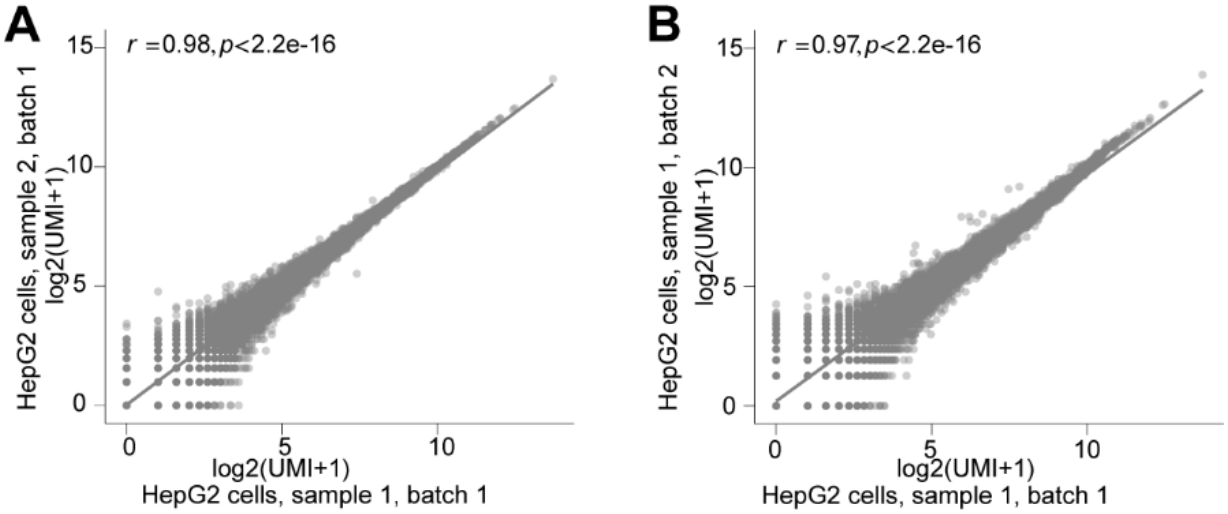
Correlation analysis of gene expression for replicated samples in HepG2 cells. **A–B**, Pearson correlations analysis of gene expression profiles between biological replicates within same experimental batch (intra-batch: **A**) or from different experimental batch (inter-batch: **B**) in HepG2 cells. Statistical significance was assessed using two-sided Student’s t test.

**Figure S2.**
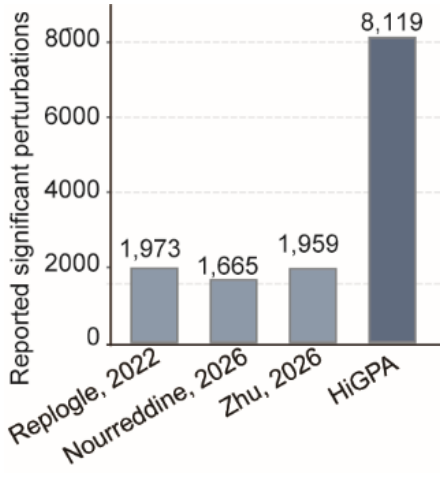
Number of reported significant perturbations across the indicated datasets.

**Figure S3.**
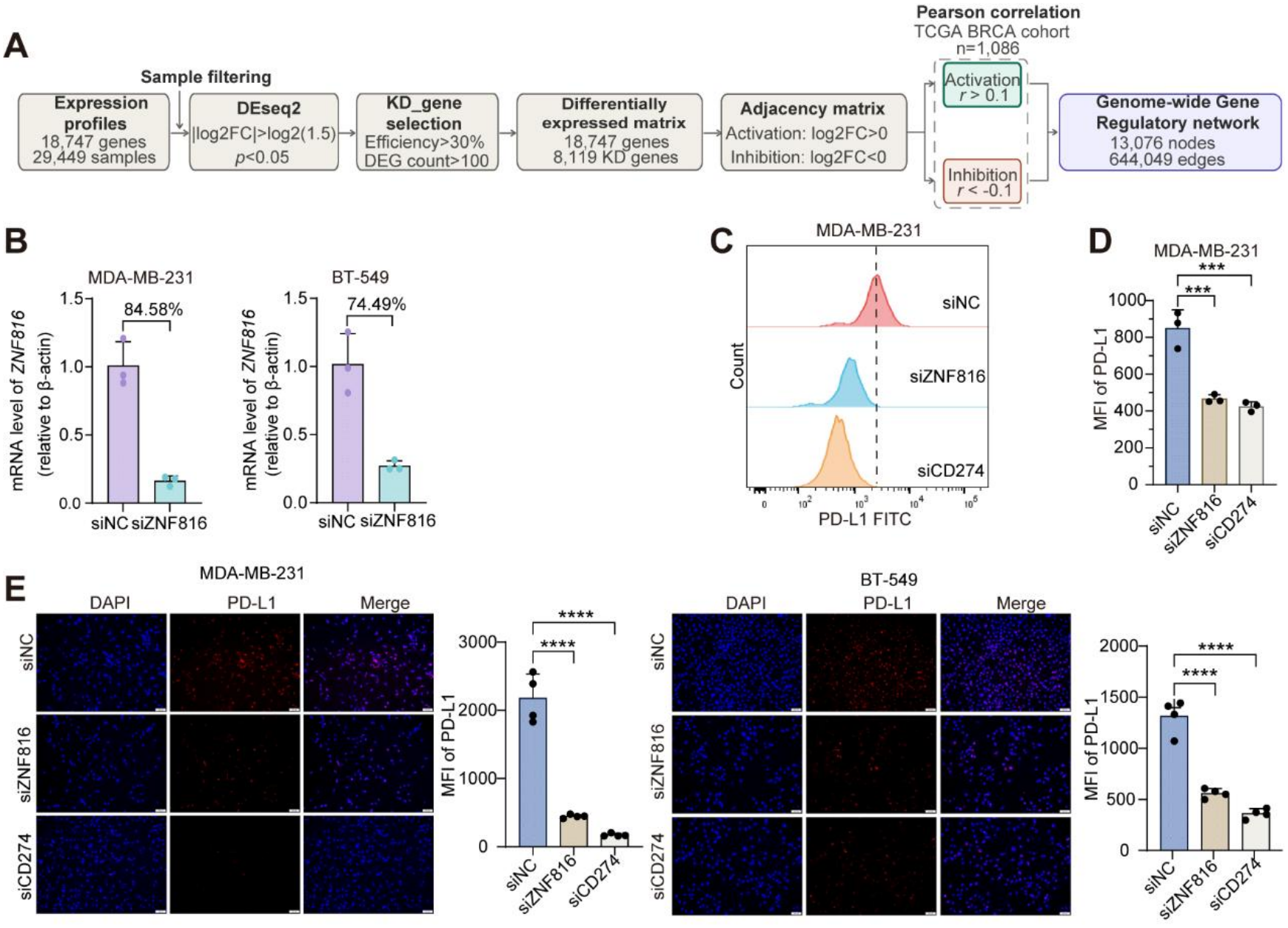
Construction of the genome-wide regulatory network and validation of ZNF816-dependent PD-L1 regulation. **A**, Schematic workflow for reconstruction of the genome-wide regulatory network by integrating perturbation-induced transcriptional responses with gene–gene expression correlations in breast cancer samples from The Cancer Genome Atlas (TCGA). **B**, RT-qPCR analysis of *ZNF816* mRNA levels following *ZNF816* knockdown in MDA-MB-231 and BT-549 cells. Knockdown efficiencies are indicated. **C**, Representative flow-cytometry distributions of cell-surface PD-L1 expression in MDA-MB-231cells transfected with negative-control siRNA (siNC), ZNF816-targeting siRNA (siZNF816), or *CD274*-targeting siRNA (siCD274). **D**, Quantification of PD-L1 mean fluorescence intensity (MFI) from the flow-cytometry analysis shown in (**C**). **E**, Representative immunofluorescence images and corresponding quantification of PD-L1 expression in MDA-MB-231 and BT-549 cells following the indicated siRNA treatments. Nuclei were stained with DAPI. Scale bar, 100 μm. Data are presented as mean ± SD. Data in (**B**), (**D**), and (**E**) are presented as mean ± SD for three biological replicates (n=3). Statistical significance was assessed using two-sided Student’s t test (**B**), and ordinary one-way ANOVA followed by Tukey’s multiple comparisons test (**D–E**). \**p* < 0.05, \*\*\**p* < 0.001, and \*\*\*\**p* < 0.0001.

**Figure S4.**
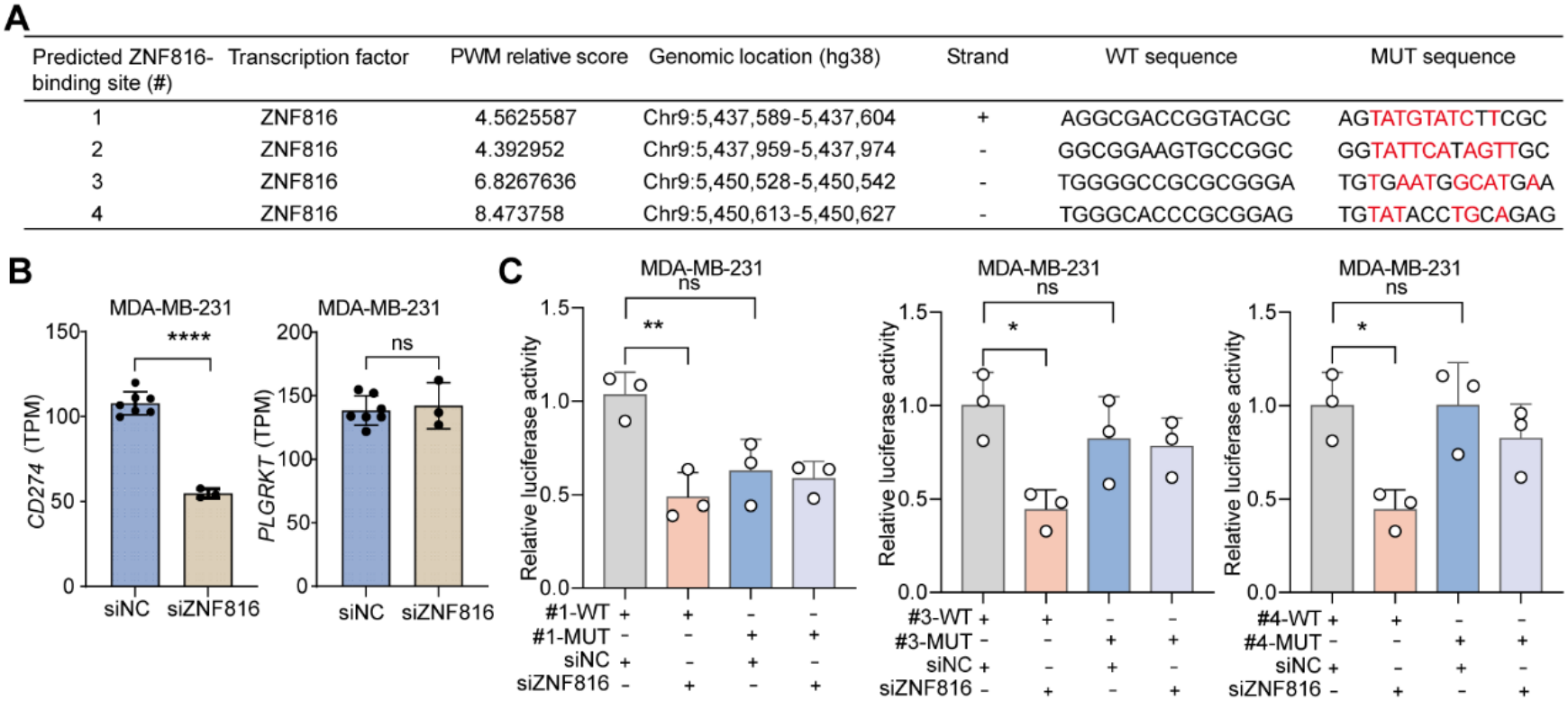
Identification and functional evaluation of candidate ZNF816 regulatory motifs at the *CD274* locus. **A**, JASPAR motif analysis of the ZNF816-occupied regulatory region near the *CD274* transcription start site, identifying four candidate ZNF816 motif occurrences (#1–#4). The wild-type (WT) sequences and corresponding mutant (MUT) sequences used for functional analysis are shown. **B**, *CD274* and *PLGRKT* expression in the HiMAP-seq dataset following *ZNF816* knockdown. *CD274* expression was significantly decreased, whereas *PLGRKT* expression was not significantly altered. **C**, Relative luciferase activities of reporter constructs containing wild-type or mutant sequences for candidate ZNF816 motif occurrences #1, #3, and #4. Mutation of these three candidate motifs did not significantly alter reporter activity. Data in (**B**) are presented as mean ± SD for the siZNF816 (n=3 biological replicates) and siNC (n=7 randomly selected biological replicate from the same plate) groups, where applicable. Statistical significance in (**B**) was assessed using two-sided Student’s t test. Statistical significance in (**C**) was assessed using ordinary one-way ANOVA followed by Tukey’s multiple comparisons test. ns, not significant; \**p* < 0.05, \*\**p* < 0.01, and \*\*\*\**p* < 0.0001.

**Figure S5.**
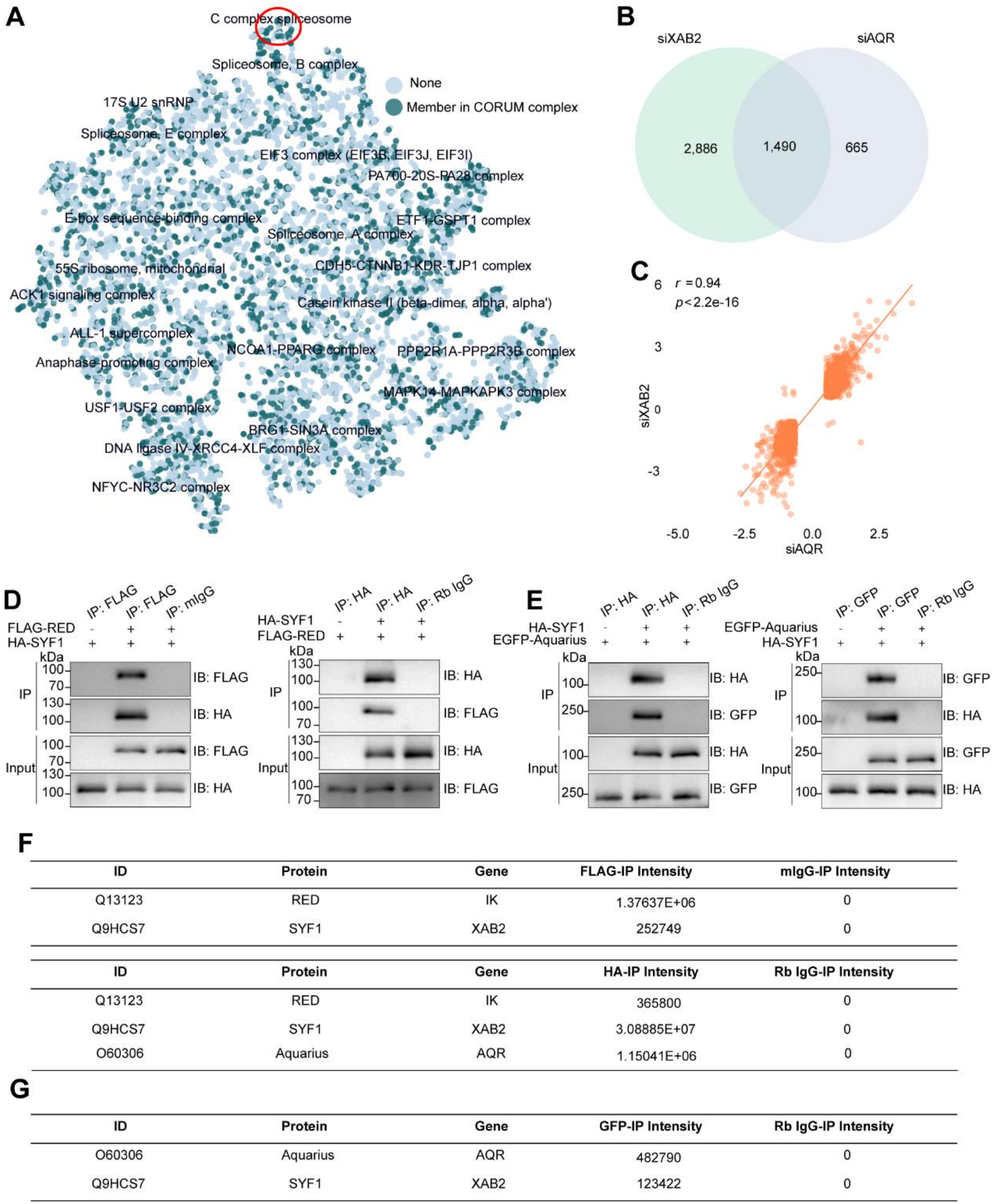
Perturbation similarity mapping uncovers functional couplings. **A**, t-SNE representation of gene perturbations based on transcriptional responses across the 4,551 HVGs. Dark cyan nodes indicate genes encoding proteins belonging of CORUM-annotated protein complexes. **B**, Venn diagram showing the overlap between differentially expressed genes (DEGs) following *XAB2* and *AQR* knockdown. **C**, Scatterplot comparing log2(fold change) following *XAB2* and *AQR* knockdown for the 1,490 DEGs shared between the two perturbations. The Pearson correlation coefficient (r) and corresponding *p* value are indicated. **D**, Co-immunoprecipitation (co-IP) analysis of RED (encoded by *IK*) and SYF1 (encoded by *XAB2*) in HEK293T cells expression FLAG-RED and HA-SYF1. Cell lysates were subjected to affinity purification followed by western blotting with the indicated antibodies. **E**, Co-IP analysis of SYF1 and Aquarius in HEK293T cells expressing HA-SYF1 and EGFP-Aquarius, performed as in (**D**). **F**, Affinity purification–mass spectrometry analysis of RED and SYF1. SYF1 was detected among proteins enriched in RED affinity purifications, and RED was reciprocally detected in SYF1 affinity purifications. **G**, Affinity purification–mass spectrometry analysis of the established SYF1–AQR association. AQR was detected among proteins enriched in SYF1 affinity purifications, and SYF1 was reciprocally detected in AQR affinity purifications. Statistical significance in (**C**) was assessed using two-sided Student’s t test.

**Figure S6.**
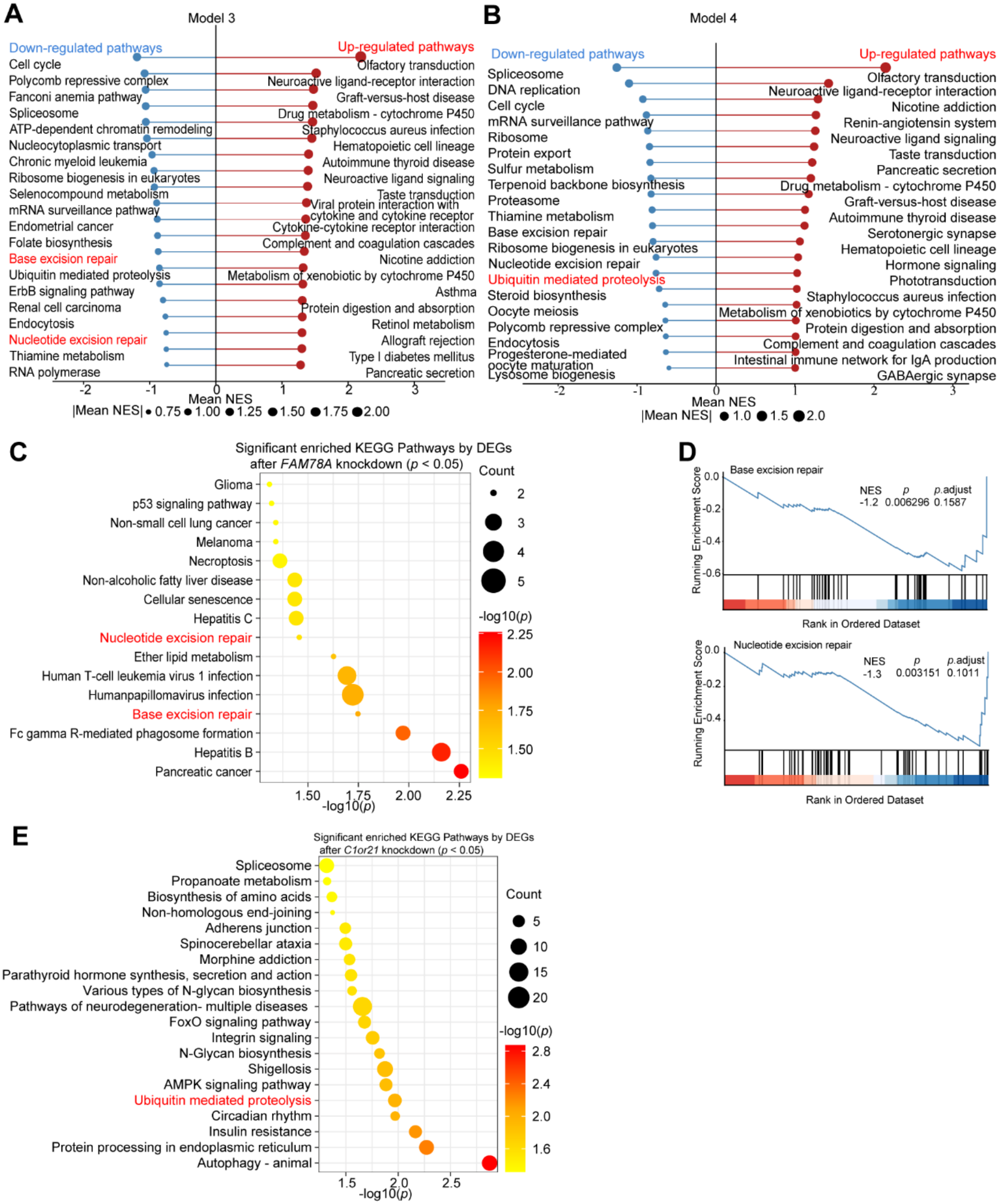
Pathway analyses support functional context of unannotated genes. **A– B:** Top 20 up-regulated and down-regulated KEGG pathways associated with 89 gene perturbations in module 3 (**A**) and 469 gene perturbations in module 4 (**B**), ranked according to NES. **C**, KEGG pathway enrichment analysis of DEGs following *FAM78A* knockdown. Bubble size indicates the number of DEGs associated with each pathway, and color indicates the statistical significance of enrichment. **D**, GSEA plots for base excision repair and nucleotide excision repair following *FAM78A* knockdown. Normalized enrichment scores (NESs) and corresponding statistical significance are indicated. **E**, KEGG pathway enrichment analysis of DEGs following *C1orf21* knockdown. *p* values in (**D**) were adjusted using the Benjamini–Hochberg method.

**Figure S7.**
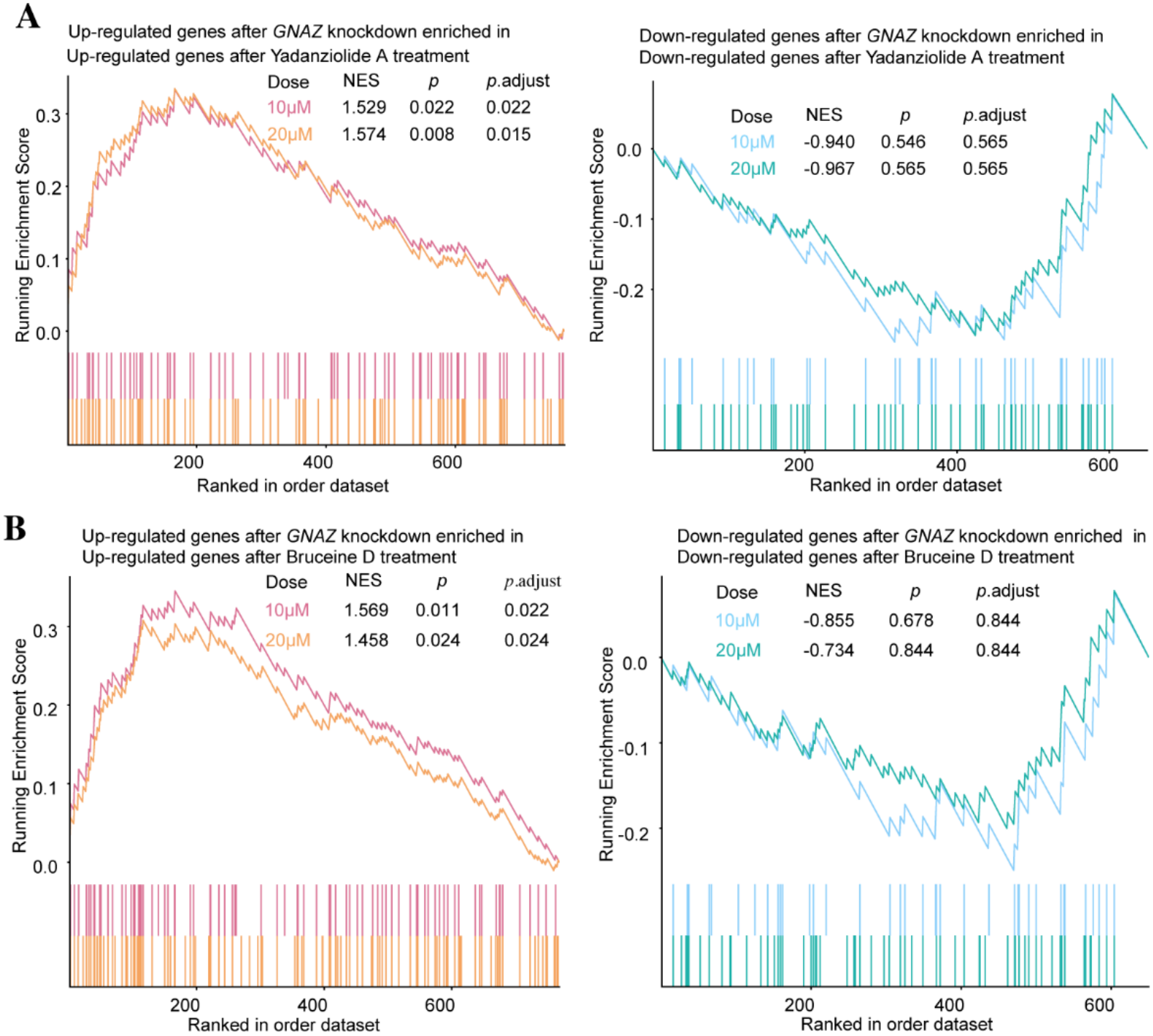
GSEA analyses show the concordant regulation of downstream genes following *GNAZ* knockdown and Yadanziolide A or Bruceine D treatment. A–B, GSEA analysis displaying the high consistency of DEGs between *GNAZ* knockdown and Yadanziolide A (A) or Bruceine D (B) treatment. *p* values were adjusted using the Benjamini–Hochberg method.

**Figure S8.**
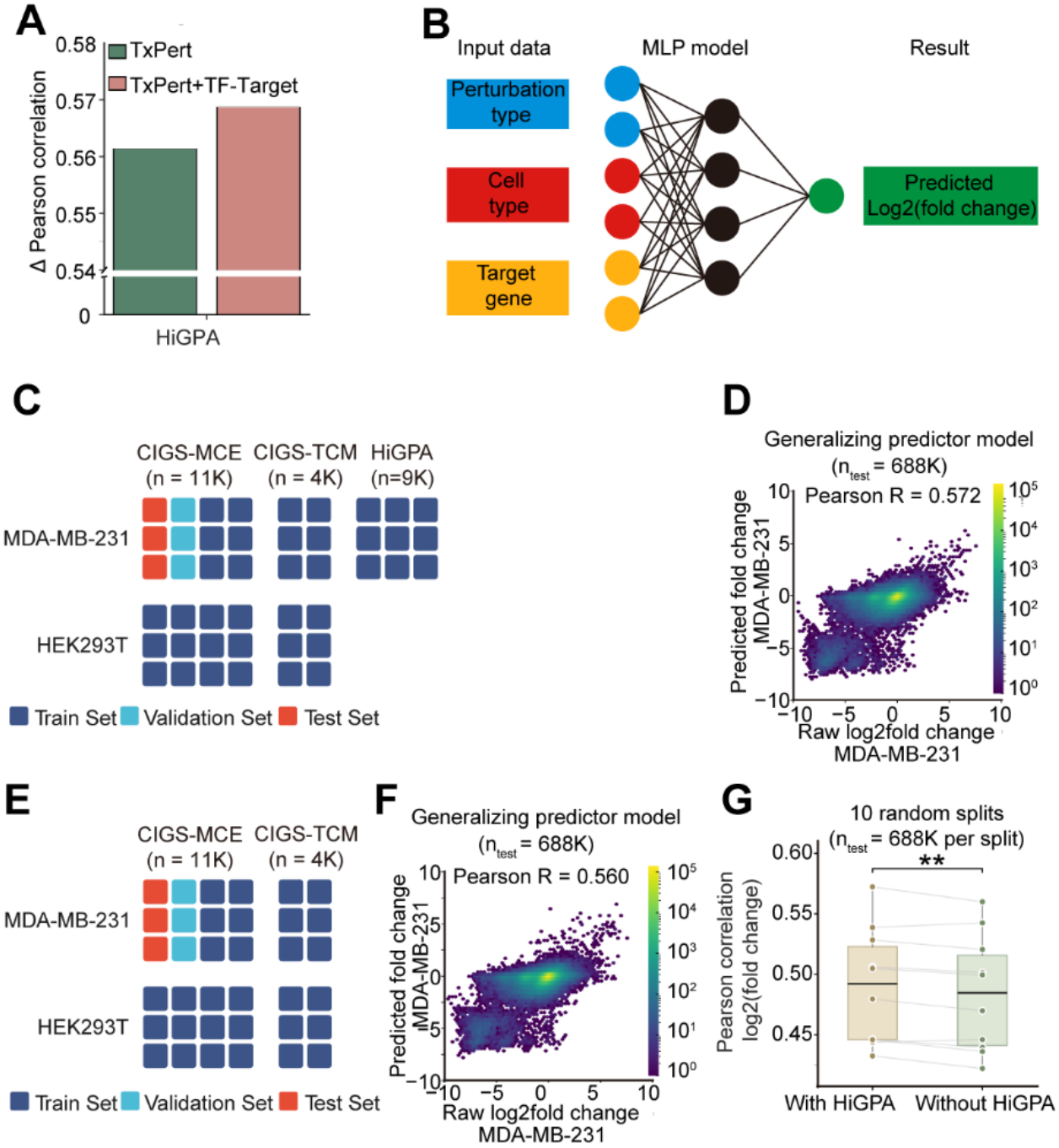
Effects of transcriptomic depth, perturbation coverage, regulatory prior knowledge, and training data composition on virtual cell modeling. A, Change in predictive performance, measured by Pearson correlation, for Txpert with or without incorporation of TF–target regulatory information. B, Schematic of the multilayer perceptron (MLP) model. Perturbation type, cell type, and target-gene information are provided as model inputs to predict perturbation-induced log2(fold change). C, Data partitioning used for the generalizing model, in which part of MDA-MB-231 CIGS-MCE profiles were incorporated into model training together with HiGPA data. D, Comparison of raw and predicted perturbation-induced log2(fold change) for held-out MDA-MB-231 perturbations using the generalizing model. Color indicates point density; Pearson correlation coefficients are indicated. E, Data partitioning used for the generalizing model, in which no MDA-MB-231 CIGS-MCE profiles were incorporated into model training together without HiGPA data. F, Comparison of raw and predicted perturbation-induced log2(fold change) for held-out MDA-MB-231 perturbations using the generalizing model. Color indicates point density; Pearson correlation coefficients are indicated. G, Paired comparison of Pearson correlations between observed and predicted log2(fold change) for models trained with or without genetic perturbation data under a 30% masking setting. Lines connect matched evaluations. Statistical significance in (G) was assessed using two-sided paired Student’s t test. \*\**p* < 0.01.

